# Revealing fitness priorities from nutritional choices

**DOI:** 10.64898/2026.12.16.774590

**Authors:** Juliano Morimoto, Jonathan Z. Shik

**Affiliations:** Faculty of Philosophy, Sciences and Letters of Ribeirão Preto, University of São Paulo (USP), Ribeirão Preto - SP, 14040-900 Brazil; Programa de Pós-graduação em Ecologia e Conservação, Federal University of Paraná, Curitiba, Brazil; Section for Ecology and Evolution, Department of Biology, University of Copenhagen, Copenhagen 2100, Denmark; Smithsonian Tropical Research Institute, Apartado Postal, Balboa, Ancon 0843-03092, Panama

**Keywords:** optimization, optimal foraging, nutritional ecology, theoretical ecology, nutritional geometry, revealed preference, inverse optimisation, Pareto optimality, life-history trade-offs, intake target, lifespan, reproduction, *Drosophila*

## Abstract

Foods affect many fitness traits at once, yet the relative importance of these traits is rarely inferred from dietary choices. We treat these choices as the solution of an optimisation problem and solve it in reverse. Our method tests whether any non-negative weighting of measured traits, given costs of eating and the foods available, makes a choice optimal, estimates exchange rates between traits, and identifies the direction in which unmeasured objectives pull. In four insect species and leafcutter ants foraging for their fungal cultivar, measured traits alone favoured higher intake than observed. With costs included, one objective predicted intake across dozens of treatments and revealed contrasting priorities. Female *Drosophila* ate as if maximising the daily rate of egg production rather than lifetime egg number, whereas final-instar crickets prioritised adult size over growth rate. Dietary choices can therefore reveal fitness priorities, even when the traits shaping them are only partly known.

## Introduction

What an animal eats affects almost everything about its fitness. Diets that maximise reproduction often shorten life, diets that maximise growth may compromise immunity, and no single diet maximises every trait at once (Lee et al., 2008; Fanson et al., 2009; Solon-Biet et al., 2014; Rapkin et al., 2018). When an animal is given a choice of foods, it nonetheless settles on a particular mixture – its intake target – with remarkable consistency (Raubenheimer and Simpson, 1993; Simpson and Raubenheimer, 2012). The choice therefore integrates many fitness consequences into one decision. Which of them does it serve, and at what exchange rate?

The Geometric Framework for Nutrition (GFN) answers two halves of this question separately. No-choice experiments, which confine animals to one of an array of experimental diets that typically vary in nutrient ratio and concentration, map how each trait responds to nutrient intake, producing a performance landscape for every trait (Simpson and Raubenheimer, 1993, 2012). Choice experiments locate the intake target (Raubenheimer and Simpson, 1997; Behmer, 2009). The two are then compared by eye, or by the distance between the target and the peak of each landscape (Lee et al., 2008; Morimoto and Lihoreau, 2019; Morimoto et al., 2023). If the target sits near the lifespan peak, animals are said to prioritise lifespan, and if it sits between peaks, they are said to compromise (Morimoto and Lihoreau, 2019). This comparison is informative but has three limits. First, peaks of different traits are measured in different units, so a target equidistant from two peaks says nothing about how much each trait is worth. Second, a target can lie away from every peak because animals pay costs of eating – handling, gut capacity, toxicity – that no landscape records (Sibly and Calow, 1986). Third, when the target is explained by no combination of the measured traits, the comparison cannot say what kind of unmeasured objective (for example, a fitness trait, nutrient or cost not included in the analysis) is at work.

Economics solved an analogous problem long ago. Revealed-preference theory infers what consumers value from what they choose, given what they could have chosen (Samuelson, 1948; Afriat, 1967), and inverse optimisation recovers the objective that makes an observed decision optimal (Ahuja and Orlin, 2001). In evolutionary biology, Pareto optimality has been used to ask whether phenotypes are optimal compromises between competing tasks, such that performance at one task cannot be improved without a loss at another (Noor and Milo, 2012; Shoval et al., 2012; Sheftel et al., 2013). Here we bring these ideas to nutrition. We treat the intake an animal selects as the solution of an optimisation problem whose objective is a weighted combination of fitness traits, limited by costs of eating and by the foods available, and we solve the problem in reverse, recovering the weights from the choice and the performance landscapes.

Three questions follow, each with a falsifiable answer. (1) Is the choice explained by the measured traits – does any non-negative weighting of them, with declared costs, make the choice optimal? (2) If so, how much of one trait is the animal willing to give up for another (the exchange rate between traits)? And (3) if not, is an unmeasured objective at work, and in which direction does it pull? We develop the method, verify it in a simulated world where the answers are known, and apply it to fruit flies (Lee et al., 2008), three cricket species (Rapkin et al., 2017, 2018; Kwon and Lee, 2024) and leafcutter ants foraging for their fungal cultivar (Shik et al., 2021; Crumière et al., 2021; Shik et al., 2026), highlighting the broad applicability of our model.

## Methods

### The model

Let ***x*** = (*x*_1_*, . . ., x_d_*) be the amounts of *d* nutrients eaten per day, and let *W_k_*(***x***) be the performance landscape of trait *k* (*k* = 1*, . . ., K*), fitted to no-choice data on a log link so that differences in *W_k_* are proportional changes in the trait. We model the intake ***x̂*** chosen by an animal as the maximiser of a weighted objective over the intakes available to it,

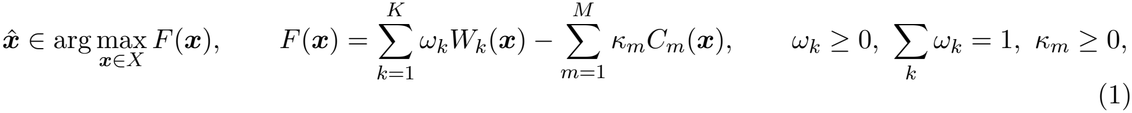

where *ω_k_* is the weight of trait *k*, *C_m_* are costs of eating whose form is declared in advance, *κ_m_* their unknown magnitudes, and *X* the set of intakes the foods offered make possible (Box 1). The *κ_m_* are effective marginal costs: the penalties on intake needed to make the choice optimal. They may arise from physiological costs, satiation, unmeasured traits that decline with intake, or aspects of food composition and taste that the nutrient axes do not capture; the model estimates their size, not their mechanism. Because the traits are fitted on a shared design, the landscape of the weighted objective has coefficients equal to the weighted average of the trait coefficients, so weighted landscapes never need refitting.

### First condition: balance

If ***x̂*** maximises *F*, the gradients of the traits, costs and constraints must cancel there (the Karush–Kuhn–Tucker condition; Karush 1939; Kuhn and Tucker 1951):

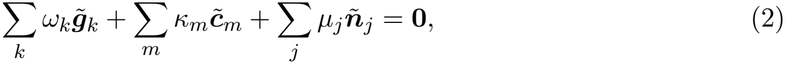

where ***g̃****_k_* = *D∇W_k_*(***x̂***) is the uphill arrow of trait *k* in proportional coordinates (*D* = diag(***x̂***); each component is the change in trait *k* per proportional change in nutrient *j*), ***c̃****_m_* = *−D∇C_m_*(***x̂***) the ‘pay less’ arrow of cost *m*, and ***ñ****_j_* the inward normal of a food constraint that is active at ***x̂***, with multiplier *µ_j_ ≥* 0. Intakes that satisfy eqn 2 are Pareto-critical (Smale, 1973): no change of intake improves every trait at once. Geometrically, the condition holds if and only if the arrows are not all contained in one open half-space; in two dimensions, if and only if the largest angular gap between neighbouring arrows is at most *π*. We measure the departure from balance by the signed gap Γ = (largest angular gap) *− π*: Γ *≤* 0 means the arrows surround the target and the choice can be balanced; Γ *>* 0 means no non-negative weighting can balance it, and Γ is the smallest rotation that would be needed. Only arrow directions enter Γ, so the test requires no estimate of the weights and is invariant to any increasing monotone transformation of the traits. *Costs and walls.* The test is informative because it uses only arrows declared in advance.

Each candidate cost is a ‘currency’ *V* = ***a***^T^***x*** with any increasing cost function *f* (*V*); its arrow points in the direction *−D****a*** whatever the shape of *f*, so the first-order verdict depends only on the currency. We considered total nutrients eaten, food volume (which rises as food is diluted), food dry mass, a proportional scale of intake, and separate costs of protein and carbohydrate (see Supplementary Material S1). Food constraints are not forces but limits: an animal offered two foods cannot eat a ratio beyond the more extreme one. When the target lies on such a wall, the wall absorbs the part of the pull that crosses it (*µ_j_ ≥* 0) but not the part along it, which must be met by a cost (Fig. 1d).

**Figure 1:**
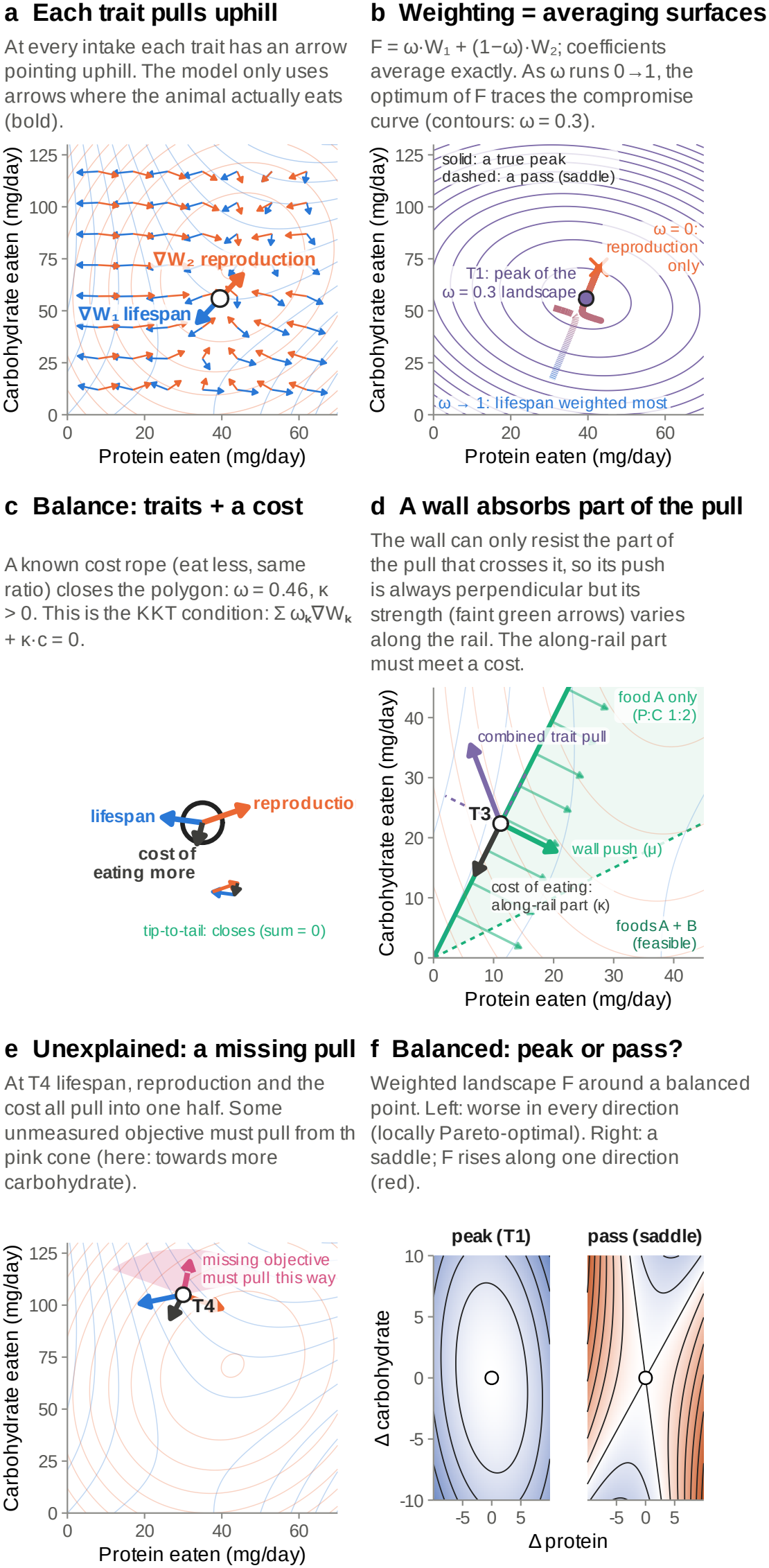
How the inverse model works, in a simulated world with known landscapes. (a) Each trait has an uphill arrow at every intake (blue, lifespan; orange, reproduction). (b) Weighting traits averages their surfaces: as the weight *ω* on lifespan runs from 0 to 1, the optimum of the weighted landscape traces a compromise curve of true peaks (solid) and passes (dashed). (c) Where the two traits pull to the same side, a cost of eating closes the polygon of pulls (balance, eqn 2). (d) A food wall pushes back only perpendicular to itself; the along-wall part of the pull must be met by a cost. (e) When the declared arrows fit within half a circle, nothing balances them, and the empty sector (pink) shows from where a missing objective must pull. (f) A balanced point may be a peak (Pareto compromise) or a saddle. All 16 steps are in Fig. S1.

### Weights

When eqn 2 can be satisfied, the weights compatible with balance form a convex polytope. With *d* nutrients the weights are unique when exactly *d* + 1 arrows are needed (for example, two traits and one cost in two dimensions); with more arrows, a range of weights balances equally well. The exchange rate *ω_j_/ω_k_* is reported as an estimate when unique and otherwise as the range compatible with the choice – a set-identified quantity (Manski, 2003) – whose ends are computed by linear programming. An end of the range is infinite when the choice can be balanced with one trait’s weight at zero; we therefore also report each trait’s share of the total weight, which lies between 0 and 1. Because log-scale traits are elasticities, *ω_j_/ω_k_* is a marginal rate of substitution: at the chosen intake, a 1% gain in trait *j* is worth a *ω_j_/ω_k_*% loss in trait *k*. Unlike Γ, the weights depend on the scale of the traits: they refer to proportional changes, and a different scale would change their values.

### Second condition: a true optimum

A balanced intake is a local maximum only if the weighted objective curves downward along every feasible direction. Balanced points that fail this test are passes or troughs of *F* (Fig. 1f). We call a balanced, locally stable target a Pareto compromise: this is a local, not necessarily global, optimum. The curvature of a cost is unknown, so we report the minimum elasticity of marginal cost, *e*_min_, that would make the target stable (*e* = *V f* ^′′^*/f* ^′^: 0 for a linear cost, 1 for a quadratic one; Supplementary Material S1).

### Missing objectives

When no declared arrow set can balance the target, an unmeasured objective with gradient ***h̃*** would restore balance if and only if ***h̃*** *∈ −*cone*{****g̃****_k_,* ***c̃****_m_,* ***ñ****_j_}*. We report this cone of admissible directions and its central direction (Fig. 1e). The diagnosis has a limit that more data cannot remove: an unmeasured objective whose arrow, at every target, equals a fixed non-negative combination of the declared arrows is indistinguishable from a change in the weights and costs, and is absorbed by them. Missing objectives are detectable only when the declared arrows cannot reproduce their pull consistently across treatments. Directions are angles in log-intake coordinates measured from the protein axis: 0^◦^ = more protein, 90^◦^ = more carbohydrate, 180^◦^ = less protein, 270^◦^ = less carbohydrate, 225^◦^ = less of both in equal proportion.

### One choice versus many: two estimation modes

*Single-target mode* evaluates the two conditions at one observed target. *Multi-target mode* analyses all choice and no-choice treatments of an experiment together, using the fact that the same weights and costs must hold in every treatment. A single parameter vector is fitted jointly to all treatments: for each, the model predicts the global maximiser of *F* over the foods offered, computed exactly (Supplementary Material S1) – the mixture of the two foods in a choice treatment, or the amount eaten of the single food in a no-choice treatment – and observed log intakes are modelled as the prediction plus treatment-level error. Each treatment adds constraints, so ranges that are wide for one choice can collapse to an estimate. Cost currencies and shapes (linear, quadratic) are compared by AICc (Burnham and Anderson, 2002), and predictive accuracy by leave-one-treatment-out cross-validation.

### Uncertainty and chance

All quantities are recomputed in a stratified bootstrap that resamples individuals within no-choice diets (keeping all traits of an individual together), refits every landscape, and resamples choice individuals within treatments. Inference on balance uses the signed gap Γ, which, unlike a non-negative distance, has no boundary at zero (Andrews, 2000); verdicts are reported as proportions of replicates. Because adding costs makes balance easier, as adding predictors raises *R*^2^, we compare the target with the diets of the experiment itself: the empirical null *π* is the fraction of the no-choice design region at which the same arrow set balances, and we report the share of design diets that are less balanced than the target. Because the landscapes are themselves estimated, uncertainty in multi-target mode is assessed by a bootstrap that refits the landscapes (1000 refits); profile-likelihood intervals, which treat the landscapes as known, were too narrow in simulations and are shown for illustration only (Supplementary Material S5). Full details, the reliability flag attached to every exchange rate and a simulation study are in Supplementary Material S2–S5.

### Simulated and empirical data

#### Known-truth world

Two log-scale quadratic traits (a saddle-shaped ‘lifespan’ and a peaked ‘reproduction’; Fig. S1) were combined with weights *ω* = (0.4, 0.6) and a linear cost of food volume. We simulated no-choice experiments (8 protein:carbohydrate ratios *×* 3 concentrations, 12 individuals per diet, amounts eaten set by the same objective plus noise) and choice experiments (12 treatments: six pairs of foods at two concentrations, 20 individuals each; single-target analyses used six of them). A third objective, rising with protein, was added and hidden from the analysis to test detection of missing objectives; its direction was chosen to differ from every declared arrow. The same candidate costs were declared for every simulated and empirical system. A second world with weights *ω* = (0.25, 0.75) was used to check the coverage of multi-target intervals.

*Empirical systems.* (i) *Drosophila melanogaster* females: lifespan and daily egg production on 28 no-choice diets (7 ratios *×* 4 concentrations, 1008 flies, 973 with complete records) and intake of individual flies in 9 two-food choice treatments crossing three yeast and three sucrose concentrations (Lee et al., 2008), measured as mean daily intake over days 0–6, the period over which intake was measured for the no-choice landscapes (Lee et al., 2008) (188 flies; individual-level data provided by K. P. Lee). (ii) *Teleogryllus commodus*: lifespan and daily reproductive effort, by sex (Rapkin et al., 2017). (iii) *Gryllodes sigillatus*: egg production (females) or calling effort (males) and encapsulation ability (Rapkin et al., 2018). (iv) *Gryllus bimaculatus*, final (eighth) nymphal stadium: adult dry mass and stadium duration (shorter is better) of 204 individuals on 24 no-choice diets spanning 21–84% protein plus carbohydrate and protein:carbohydrate ratios from 5:1 to 1:8 (Kwon and Lee, 2025), and the amounts of each food eaten over the stadium in four two-food choice treatments (73 nymphs), digitised from Kwon and Lee (2024) (Supplementary Material S9). Initial dry mass entered the landscapes as a covariate. On the log scale, equal weights on adult mass and on the inverse of stadium duration correspond to maximising mean growth rate over the stadium. (v) The fungal cultivar (*Leucoagaricus gongylophorus*) of the leafcutter ant *Atta colombica*: in vitro growth area and staphyla density on 798 agar-based substrates (two experiments, entered as a covariate; Shik et al. 2021; Crumière et al. 2021) gave the landscapes, and the protein and total non-structural carbohydrate content of plant fragments foraged by free-ranging colonies in urban (Gamboa) and rainforest (Pipeline Road) habitats in Panama gave one target each (Shik et al., 2026). Here the colony chooses and the traits are those of its crop; the cultivar itself is not expected to differ between habitats, whereas the plants available to foragers do. For *T. commodus*, *G. sigillatus* and the ants the compositions of the foods offered were not available in the archived data, so these targets were analysed in single-target mode without food walls; *Drosophila* and *G. bimaculatus*, for which both food compositions and a dilution series are available, were analysed in both modes. Analyses were run in R v 4.6.1 (Supplementary Material S11).

## Results

### The method recovers known weights, costs and missing objectives

In the known-truth world (50 simulated experiments), single-target analyses recovered the exchange rate between reproduction and lifespan at choices that lay inside the cone of the foods offered (estimates across experiments: median 1.44, interquartile range 1.27–1.63, against a true 1.5; 95% intervals covered the true rate in 90% of cases; Fig. 2a). Choices pressed against a food wall returned ranges, whose 95% intervals contained the true rate in 80 of 85 cases in 40 further simulated experiments (94%; Supplementary Material S5). The multi-target mode identified the cost currency. A linear cost of food volume was preferred over a cost of total nutrients and over nutrient-specific costs by ΔAICc *>* 100 when choice and no-choice treatments were fitted together (*>* 75 with choice treatments alone), its estimated magnitude (0.0043) was close to the true 0.004, and the weight on lifespan was 0.34 against a true 0.40 (Fig. 2b). Across 32 simulated experiments in two worlds with different weights, the true cost currency was always selected (by ΔAICc *>* 58), and landscape-bootstrap 95% intervals for ln(*ω*_2_*/ω*_1_) covered the true value in 95% and 92% of experiments (Table S11). Rates flagged robust covered the true rate in 90% of cases, and none was flagged robust when an objective was hidden (Table S10).

**Figure 2:**
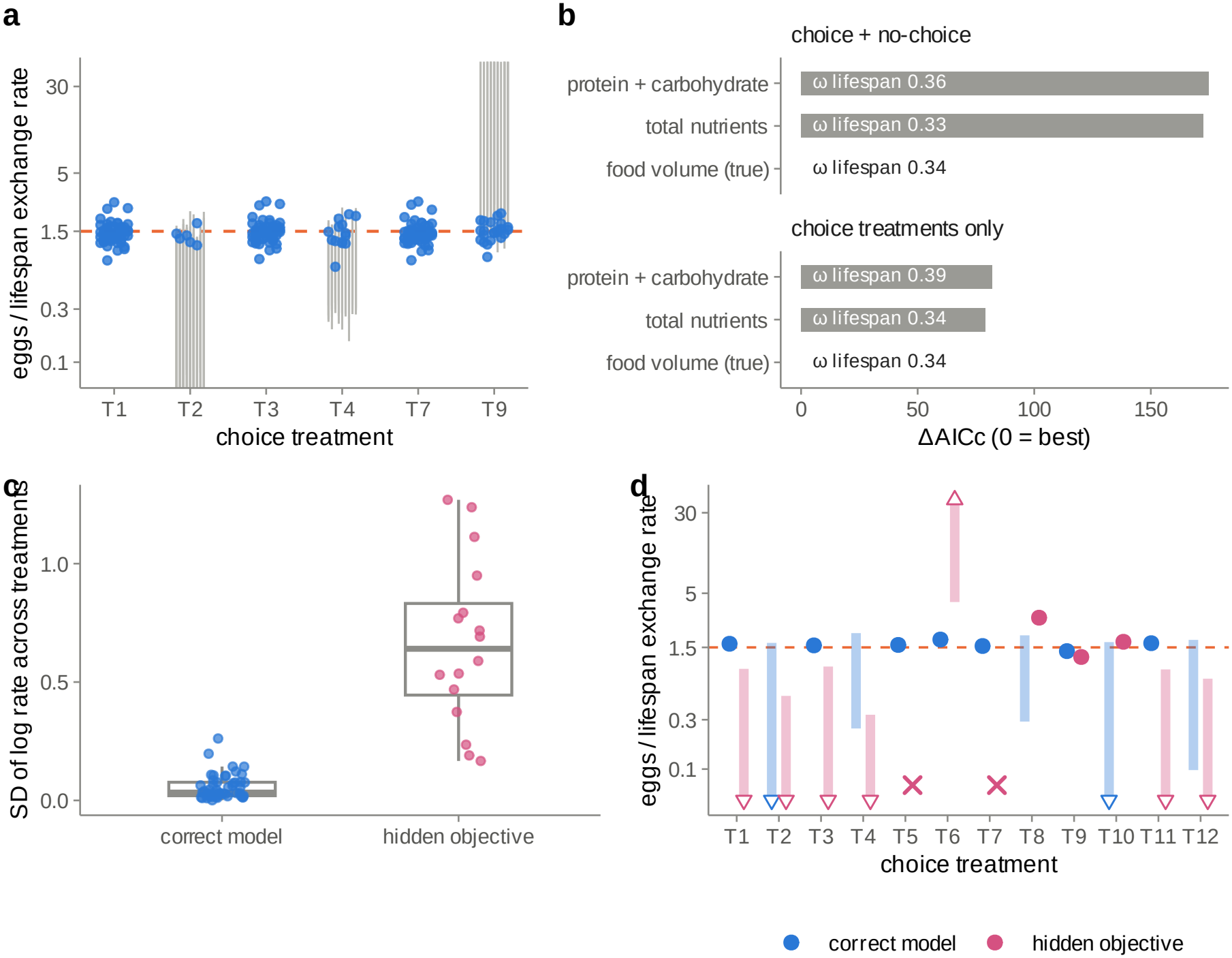
Validation in a simulated world with known weights, costs and objectives. (a) Exchange rates recovered at six choice treatments in 50 simulated experiments: points, estimates at interior choices; grey bars, ranges at choices against a food wall; dashed line, true rate (1.5). (b) Multitarget mode: ΔAICc of alternative cost currencies when the true cost is food volume, fitted to choice and no-choice treatments together or to choice treatments only; labels give the recovered weight on lifespan (true 0.40). (c) A hidden third objective makes revealed weights disagree: standard deviation of the log exchange rate across the interior choices of each simulated experiment. (d) Rates recovered at each treatment of one simulated experiment with the correct model (blue) and with a hidden objective (pink): points, unique estimates; bars, ranges of rates compatible with the choice (triangles, range open-ended beyond the axis); crosses, choice not balanced by any weighting. With the correct model all estimates lie close to the true rate (1.4–1.8) and all ranges contain it; with a hidden objective estimates scatter and several ranges exclude it.

A hidden objective was rarely visible at a single choice. With two nutrients, two traits and one cost can balance almost any choice, so an animal that also pursues a hidden goal still looks optimal at one choice; the measured traits simply receive different weights. The probability of balance at interior choices fell only from 0.98 to 0.71, and choices against a wall were balanced whatever pulled them there. The hidden objective was revealed instead by inconsistency, because the weights needed to explain one food pair differed from those needed to explain another. When the model was correct, the rates estimated at different interior choices of the same experiment agreed closely (median standard deviation of the log rate 0.03); with a hidden objective they disagreed (0.64; Fig. 2c,d). Testing whether one set of weights explains all treatments – the multi-target mode – is therefore the decisive test of whether the measured traits suffice (Supplementary Material S5).

### Fruit flies maximise the daily rate of egg production, constrained by costs of eating

Contrary to the interpretation that flies chose their diet to maximise lifetime egg production (Lee et al., 2008), lifespan and daily egg production did not explain the choice in any of the nine treatments. At every target the arrows of the two traits pointed to the same side – towards eating more – and the signed gap was large (Γ = 125^◦^–151^◦^, all bootstrap intervals above zero; Fig. 3a,b). The result held for quadratic, cubic and thin-plate surfaces and for every trait scale (Supplementary Material S6). On all 24 no-choice diets that contained protein, both traits would likewise have increased had flies eaten more of the same food (Supplementary Material S6). The missing pull pointed consistently towards eating less carbohydrate (265^◦^–269^◦^ at all nine targets; Fig. 3c).

**Figure 3:**
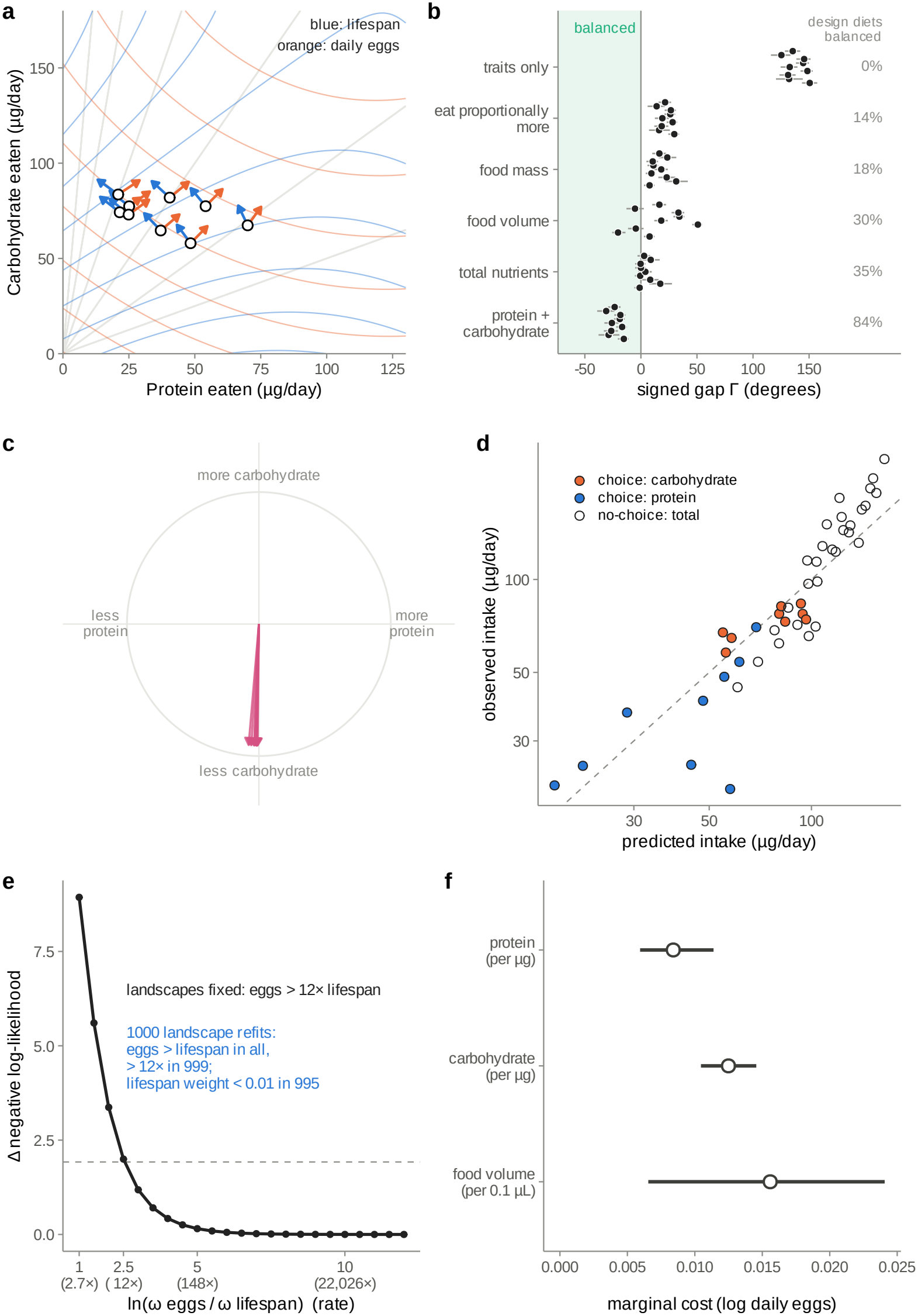
What female *Drosophila* value when they choose food (data of Lee et al. 2008). (a) Landscapes of lifespan (blue) and daily egg production (orange), the nine choice targets (circles) and the uphill arrows of both traits at each; grey lines, the 28 no-choice diets. (b) Signed gap Γ at each target (median and 95% interval, 1000 bootstrap replicates) with traits only and with each declared cost set; negative values (green) are balanced; right, the share of design diets at which the same set balances. (c) Direction of the missing pull at each target, traits only. (d) Multi-target mode: intake predicted by one objective with costs of food volume, protein and carbohydrate against intake observed, for the nine choice treatments (filled; protein and carbohydrate) and the 28 no-choice diets (open; total intake). (e) Profile likelihood of ln(*ω*_eggs_*/ω*_lifespan_) with the landscapes held at their fitted values (dashed line, 95% threshold; values in brackets, the exchange rate); text in blue summarises the 1000 landscape-bootstrap refits, which carry the landscape uncertainty and are the basis of inference. (f) Marginal costs in units of log daily egg production (median and 95% interval over 1000 bootstrap refits of the landscapes); the volume cost is shown per 0.1 µL to share the axis.

Declared costs of eating closed the gap only in specific currencies. A cost of food dry mass or of eating proportionally more of everything never balanced the choice; a cost of food volume balanced three of nine treatments (those with the more dilute sucrose solutions); a cost of total nutrients balanced four treatments with probability 0.49–0.69. Separate costs of protein and carbohydrate balanced every treatment, and every balanced target was a Pareto compromise (probability 0.93–0.99), but this cost set also balanced 84% of the diets in the experimental design, and the weights it allowed spanned a wide range: lifespan’s share of the weight was compatible with anything from 0 to 65% (Fig. 3b). No single choice could therefore say how flies weigh lifespan against eggs.

Analysing all treatments together resolved this. In multi-target mode, one objective with costs of food volume, protein and carbohydrate predicted the intakes chosen in the nine choice treatments and the amounts eaten on the 28 no-choice diets (residual scatter 0.24 on the log scale; leave-one-treatment-out error 0.29; Fig. 3d), and was preferred over every other cost currency by ΔAICc *≥* 23, and over the same currencies with quadratic costs by ΔAICc = 7.5 (Table S1). Within this model, the weight on lifespan was effectively zero: in all 1000 bootstrap refits of the landscapes eggs were weighted above lifespan, in 999 by more than 12 times, and in 995 the lifespan weight was below 0.01 (Fig. 3e). With the landscapes held at their fitted values, the profile likelihood bounds the exchange rate at more than 12 times; a deliberately conservative bound that adds landscape uncertainty fell to 2.9 times but still excluded equal weights (Supplementary Material S5). The marginal costs, in units of log daily egg production, were 0.0084 [95% CI 0.0059, 0.0114] per µg protein, 0.0125 [0.0105, 0.0146] per µg carbohydrate and 0.16 [0.07, 0.24] per µL of food. Thus, carbohydrate was about 1.5 times (1.1–2.1) costlier than protein per unit mass, matching the direction of the missing pull found at single targets. The weights also allow explicit tests of what flies maximise (Table S5). Maximising lifetime egg number – the product of lifespan and daily egg production, which holds exactly for every fly – implies equal weights on the two log-scale traits; this hypothesis was strongly rejected with the fitted landscapes (likelihood ratio 91.2, *P <* 10^−20^; ΔAICc = 91), and equal weights lay outside every landscape refit, as was maximising lifespan alone (ΔAICc = 158). Fitting lifetime egg number directly as a single trait gave the same conclusion (ΔAICc = 58 against the daily rate). The two constructions differ only through the within-diet covariance of lifespan and daily output (Supplementary Material S6). Maximising the daily rate of egg production alone fitted as well as the unconstrained model and had the lowest AICc. These conclusions did not depend on the period over which choice intake was measured (days 0–3 to 0–24; Table S6), we found no evidence that priorities shift with age over the first 24 days (Table S7), and eggs were still valued far above lifespan with landscapes fitted to diet means, which removes within-diet variation (Supplementary Material S6).

### Crickets prioritise adult size over development speed

As in *Drosophila*, the measured traits, adult mass and development speed, did not explain the choice of *G. bimaculatus* nymphs in their final stadium. Both arrows pointed towards eating more (Γ = 95^◦^ [60, 129]), and the missing pull pointed towards less protein (188^◦^). Pooling the treatments again identified the costs and the weights. One objective with costs of food mass, protein and carbohydrate predicted the intake chosen in the four choice treatments and the amounts eaten on the 24 no-choice diets (root-mean-square error of log intake 0.07 for choice and 0.13 for no-choice treatments; leave-one-treatment-out 0.08 and 0.13; Fig. 4d; Fig. S5), and was preferred over a cost of food mass alone by ΔAICc = 32 and over nutrient costs alone by ΔAICc = 67 (Table S8). Food mass and protein were costly (marginal costs 0.00048 [0.00030, 0.00064] per mg food and 0.0012 [0.0006, 0.0017] per mg protein, in units of log adult mass), whereas the carbohydrate cost could not be distinguished from zero (0.00043 [0, 0.0010]); protein was at least 1.6 times costlier than carbohydrate per unit mass. Within this model nymphs weighted adult mass above development speed (*ω*_mass_ = 0.98), and did so in 990 of 1000 landscape-bootstrap refits (95% bootstrap interval for ln(*ω*_mass_*/ω*_speed_) excluding equal weights, lower limit 0.47; Fig. 4e). With the landscapes held fixed, the profile likelihood bounds mass at more than twice the value of speed, whereas the conservative bound that adds landscape uncertainty, and over-covers in simulations, no longer excludes equal weights (Supplementary Material S5). Maximising mean growth rate over the stadium – equal weights on log mass and log speed – was rejected with the fitted landscapes (likelihood ratio 18.7, *P* = 1.5 *×* 10^−5^), as was maximising speed alone (likelihood ratio 76.8), whereas maximising adult mass alone fitted as well as the unconstrained model (likelihood ratio 0.01; Fig. 4f).

**Figure 4:**
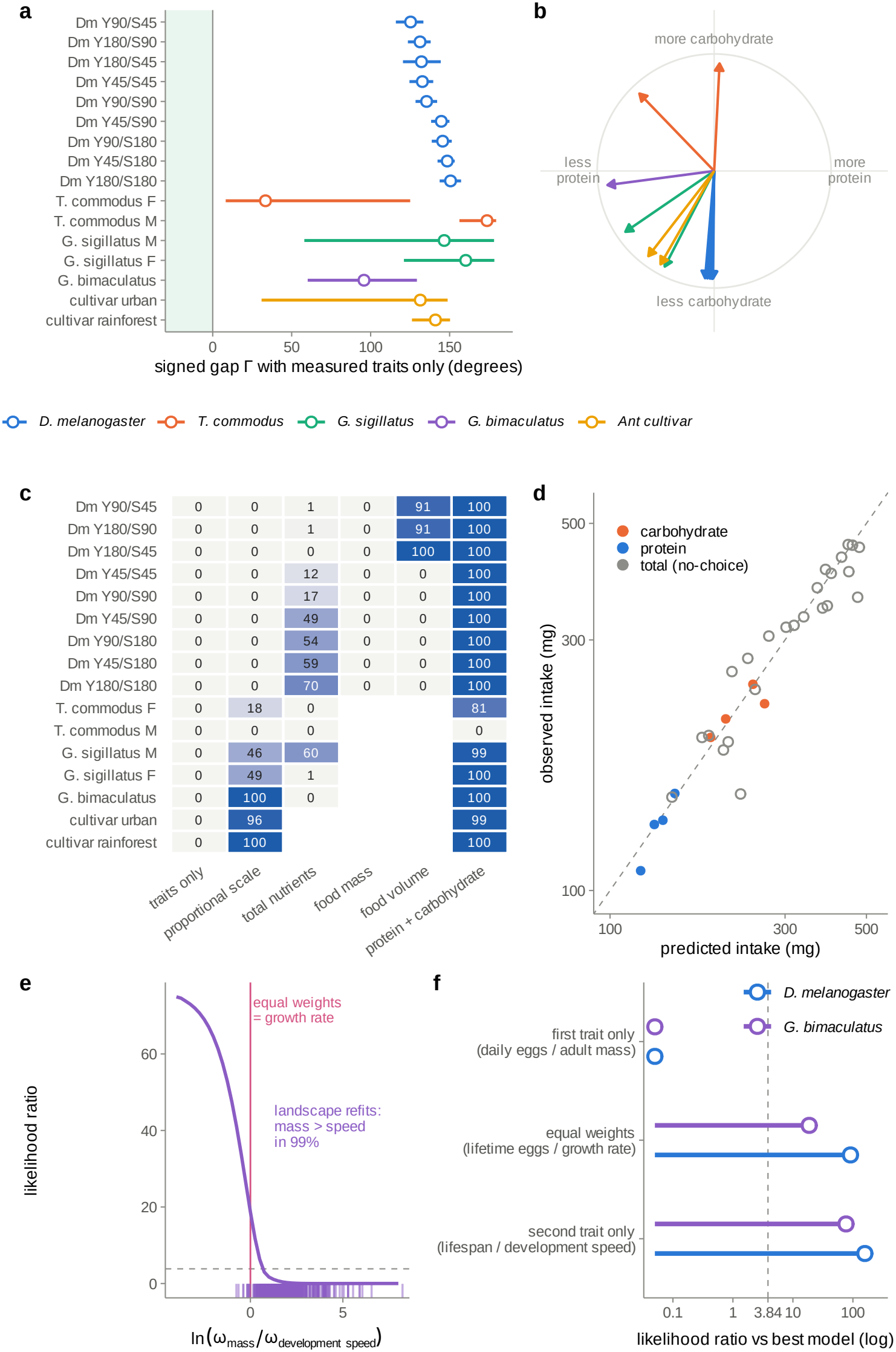
Across systems, traits alone never explain the choice; with costs, the weights reveal what is maximised. (a) Signed gap Γ with measured traits only for all 16 choice targets (median and 95% bootstrap interval); all are positive. Fly, *D. melanogaster* choice treatments (yeast and sucrose concentrations, g L*^−^*^1^); leafcutter, *A. colombica* colonies foraging for their cultivar in urban and rainforest habitats. (b) Direction of the missing pull at every target, coloured by system as in (a). (c) Percentage of bootstrap replicates in which each declared cost set balances the choice (blank, not applicable). (d–e) *G. bimaculatus* in multi-target mode (data of Kwon and Lee 2024, 2025). (d) Intake predicted by one objective with costs of food mass, protein and carbohydrate against intake observed, for four choice treatments (filled) and 24 no-choice diets (open; total intake). (e) Profile likelihood of ln(*ω*_mass_*/ω*_speed_) with the landscapes held fixed (dashed line, 95% threshold; vertical line, equal weights, i.e. maximising growth rate); ticks, estimates from landscape-bootstrap refits within the axis range (the rest lie beyond its right edge); mass was weighted above speed in 990 of 1000 refits. (f) Named hypotheses in the two multi-target systems, as likelihood ratios against the best model with the landscapes held at their fitted values (first trait only: daily eggs, adult mass; equal weights: lifetime eggs, growth rate; second trait only: lifespan, development speed); points left of the dashed line (*χ*_1_^2^, *P* = 0.05) are not rejected. Landscape uncertainty is not included here (see e and Supplementary Material S5).

### The pattern across systems

Across the 16 choice targets of five systems, measured traits alone never explained the choice: the signed gap was positive at every target and its lower 95% bound was above zero in all cases (Γ from 30^◦^ to 174^◦^; Fig. 4a; Table 1). In every system except *T. commodus*, the missing pull pointed towards eating less – of carbohydrate in flies (265^◦^–269^◦^), of both nutrients in *G. sigillatus* (214^◦^–243^◦^) and leafcutter ants (232^◦^–240^◦^, mostly carbohydrate), and of protein in *G. bimaculatus* (188^◦^; Fig. 4b). Nutrient-specific costs balanced the choices of both *G. sigillatus* sexes, *T. commodus* females, *G. bimaculatus* and leafcutter ants in both habitats, mostly as ranges of exchange rates. In leafcutter ants, the traits are those of the fungal cultivar grown in vitro, and the choice is the composition of the plant fragments that colonies forage for it. Colonies in both habitats collected less protein and carbohydrate than either cultivar trait favoured, and a single cost on the amount of plant material processed (proportional scale) explained their foraging and gave a unique exchange rate. Rainforest colonies foraged for plant fragments as if they valued cultivar growth (area) 3.2 [1.8, 5.4] times as much as staphyla production (density), and urban colonies 2.4 times, though imprecisely [0.6, 7.2]. No declared arrow set explained the choices of *T. commodus* males (Γ = 88^◦^ even with nutrient-specific costs): the missing objective pulled towards more carbohydrate (87^◦^; 47^◦^ with nutrient costs), pointing to a possible unmeasured trait that males value.

**Table 1:** Result profile for each system. Γ, signed gap with measured traits only (median and 95% bootstrap interval; B = 1000 for *Drosophila*, 100 for *G. bimaculatus* (single-target bootstrap; the multi-target weights used 1000 landscape refits), 500 otherwise); positive values mean the traits cannot explain the choice. Missing pull, direction of the missing objective in log-intake coordinates (180*^◦^* less protein, 270*^◦^* less carbohydrate, 225*^◦^* less of both). Range, exchange rate not unique (SI Table S2).

| System (traits) | Explained by traits alone? (Γ) | Missing pull | What closes the gap | Trade-off and optimum |
|---|---|---|---|---|
| *D. melanogaster* females (lifespan, daily eggs; 9 choice, 28 no-choice) | No (125°–151°, all > 0) | 265°–269°: less carbohydrate | volume + protein + carbohydrate costs (multi-target, ΔAICc ≥ 23) | eggs > 12× lifespan in 999 of 1000 landscape refits; daily egg rate maximised, lifetime egg production rejected (ΔAICc 91); lifespan weight 0 (0.07 with diet-mean landscapes); Pareto compromise at single targets (nutrient costs) |
| *T. commodus* females (lifespan, daily reproductive effort) | No (30° [8, 125]) | 134°: less protein, more carbohydrate | protein + carbohydrate costs (balanced in 81% of replicates) | range |
| *T. commodus* males (lifespan, daily reproductive effort) | No (174° [156, 179]) | 87°: more carbohydrate | none (Γ = 88° with nutrient costs) | unexplained: an unmeasured objective |
| *G. sigillatus* females (eggs, encapsulation) | No (160° [121, 178]) | 214°: less of both | protein + carbohydrate costs (100%) | range |
| *G. sigillatus* males (calling, encapsulation) | No (153° [58, 178]) | 243°: less of both, mostly carbohydrate | protein + carbohydrate costs (99%) | range |
| *G. bimaculatus* nymphs (adult mass, development speed; 4 choice, 24 no-choice) | No (95° [60, 129]) | 188°: less protein | food mass + protein (+ carbohydrate) costs (multi-target, ΔAICc ≥ 31) | mass > speed in 99% of landscape refits; adult mass favoured over growth rate (LR 18.7 with fitted landscapes) |
| Leafcutter ants, urban colonies (cultivar staphyla density, growth area) | No (133° [31, 149]) | 240°: less of both, mostly carbohydrate | proportional scale cost (96%) | area 2.4× staphyla [0.6, 7.2], imprecise; Pareto compromise |
| Leafcutter ants, rainforest colonies (cultivar staphyla density, growth area) | No (141° [126, 150]) | 232°: less of both, mostly carbohydrate | proportional scale cost (100%) | area 3.2× staphyla [1.8, 5.4]; Pareto compromise |

## Discussion

Nutritional ecology has long asked what animals regulate (Simpson and Raubenheimer, 2012; Raubenheimer et al., 2009). Here we asked what they value, turning the comparison of intake targets with performance landscapes into a test with three outcomes: explained, explained only with declared costs, or unexplained with a named missing direction.

In none of the systems analysed did the measured fitness traits explain what animals chose to eat. This was not a matter of noise: the arrows of the measured traits typically pointed to the same side of the target, towards eating more, so no weighting of them could balance the choice. Classical foraging theory takes costs of acquisition for granted (Stephens and Krebs, 1986), but in nutritional geometry intake targets are usually interpreted against landscapes as if the target were where fitness peaks (Lee et al., 2008; Simpson and Raubenheimer, 2012). Our results suggest that the target is better understood as the point where the marginal benefits of eating, summed across traits, are offset by marginal costs that landscapes do not necessarily record. Part of these costs may also reflect the experimental diets themselves. Landscapes measured on artificial diets do not capture every consequence of natural foods, such as fibre, secondary compounds or the composition of protein and carbohydrate, and any such effect that limits intake would appear in our analysis as a cost or a missing pull.

Our method also locates those costs. In *Drosophila*, the direction of the missing pull – towards less carbohydrate – was found independently at every single choice, and the multi-target fit then quantified it as an effective carbohydrate cost per microgram about 1.5 times that of protein, together with a cost of food volume. A volume cost is expected from gut capacity and ingestion time – it is how nutrient dilution constrains intake – and it explains why choices shifted with concentration as well as with composition; Lee et al. (2008) had already suggested that volumetric constraints on total intake contributed to the choices of flies offered dilute foods. A specific cost of carbohydrate is less expected and may reflect satiation by sugars, the metabolic burden of storing excess carbohydrate, or an unmeasured trait such as body condition that declines at high sugar intake. In *G. bimaculatus* nymphs the nutrient-specific cost fell instead on protein, again in the direction of the missing pull found at the single target, consistent with the costs of processing and excreting surplus nitrogen in insects that regulate carbohydrate more tightly than protein (Behmer, 2009; Kwon and Lee, 2024). The same ‘eat less’ pull appeared in every system but one, suggesting that costs of eating are a general and under-studied component of nutritional decisions, and that which nutrient is costly differs among species in ways the method can identify.

The revealed weights in flies are striking. Within the best model, females weighted daily egg production above lifespan in every one of 1000 landscape refits, by more than 12 times in all but one, and lifespan’s weight could not be distinguished from zero; when only between-diet variation was used, eggs were still valued about 14 times as much as lifespan. This revises the original conclusion that flies offered a choice of complementary foods regulated intake to maximize lifetime egg production (Lee et al., 2008). Once costs of eating are accounted for, choices are better explained by maximising the daily rate of egg production than lifetime egg number, which would require lifespan and daily output to be weighted equally. This rejects one model of lifetime output, the number of eggs laid over life, not lifetime fitness in general. When early eggs contribute more to fitness than late ones, as in a growing population or when extrinsic mortality is high, weighting the rate of reproduction above lifespan is what fitness maximisation predicts (Stephens and Krebs, 1986; Sibly and Calow, 1986). The size of the margin depends on how much of the intake–fitness relationship is taken to be causal, and the rejection of lifetime maximisation was weaker when only between-diet variation was used (ΔAICc = 3.3 when lifetime egg number was fitted directly). The cricket analysis shows that the method does not simply return ‘current output first’: final-instar nymphs weighted the mass reached at maturity above the speed of development, and took longer to get there. Larger adult insects are generally more fecund (Honěk, 1993), and in these crickets the final stadium lasted only about ten days, so favouring size is expected when the risk of a day or two more as a nymph is small relative to the benefit of size. Leafcutter-ant colonies, choosing for their crop, foraged as if they valued growth of the fungal garden above production of staphylae, the ants’ food, complementing the finding that intake targets lie nearer the cultivar’s high-performance region for growth in both habitats (Shik et al., 2026). Together, these results illustrate the kind of question our approach opens: not only whether animals regulate intake, but which currency of fitness their regulation serves at each stage of life.

Our analyses suggest three lessons for experimental design. First, single choices rarely identify weights: with two nutrients, any choice that requires more than one cost, or that presses against a food wall, yields a range, not an estimate. Ranges are still informative (a lower bound on an exchange rate, or the sign of a trade-off), but estimates require several treatments analysed jointly. Second, single choices rarely expose missing objectives, because an animal can appear optimal at one choice under several weightings of its traits. Missing objectives show up when the weights needed to explain one food pair differ from those needed for another. Choice experiments should therefore offer several food pairs that bracket the expected target widely, in line with the emphasis of the GFN on testing many nutrient combinations. Third, dilution series identify costs: because foods of different concentration change the cost of a nutrient but not its fitness value, they separate costs of volume from costs of nutrients. Thus, food concentration plays an important yet underappreciated role in animal nutritional regulation.

Three features of the data could in principle bias the weights, but none is likely to change our conclusions. First, landscapes are estimated from animals that could not choose, and within a diet, animals in better condition may both eat more and perform better. However, with landscapes fitted to diet means only, flies still weighted eggs far above lifespan and the cost conclusions were unchanged (Supplementary Material S6). Second, the cricket choice targets are digitised treatment means: they reproduced the reported protein:carbohydrate ratios, their uncertainty was propagated through the bootstrap, and left-out treatments were predicted within 15%. Digitisation is therefore unlikely to change the findings. Third, weights are relative to the traits measured. An unmeasured trait cannot be weighted, but it often leaves a signature – a missing pull at single targets, and weights that disagree across treatments – that our method can detect, unless the declared traits and costs mimic its pull in every treatment (Methods). In flies and crickets one set of weights predicted every treatment, including those left out of the fit (Fig. S5).

## Conclusion

In every system we examined, measured fitness traits alone did not explain what animals chose to eat, because animals ate less than their traits favoured. Once costs of eating were included, the weights revealed what each species prioritised: the daily rate of reproduction in adult flies and body size over growth rate in final-instar crickets. Our approach complements forward multiresponse optimisation, which combines landscapes using priorities chosen by the researcher to find optimal diets (Lynch et al., 2026); here the priorities are not chosen but revealed. Nutritional geometry has so far told us what animals eat and what their diets do to them; inverse analysis tells us what animals are trying to achieve.

## Declaration of AI use

Generative AI tools, specifically Claude Opus 5.5, were used to assist in the preparation of the code underpinning the figures and analysis, and the grammar and clarity of specific sections of the text. All scientific content, idealization of the concepts, interpretations of results and conclusions are my own.

## Data and code accessibility

Raw data and code to replicate the analysis are available in Zenodo: https://doi.org/10.5281/zenodo.24506547.

## Authors’ contributions

J.M.: conceptualization, formal analysis, methodology, software, visualization, writing—original draft, writing—review and editing. J.S: writing—original draft, writing—review and editing.

## Acknowledgements

JM is supported by funding from the São Paulo Research Foundation (FAPESP) – Young Investigator Award 2025/10520-9. JZS was funded by a Villum Foundation Grant (VEX Grant no. 50281), and a Semper Ardens: Accelerate Grant (CF22-0664) from the Carlsberg Foundation, Denmark (https://www.carlsbergfondet.dk).

## Statement of authorship

JM conceived the study, developed the model, wrote the software, analysed the data and wrote the manuscript. JZS wrote the manuscript.

## Data accessibility statement

All data analysed are previously published (sources in Supporting Information S9), except the individual-level *Drosophila* choice data, provided by K. P. Lee. Code and data to reproduce every analysis, figure and table will be archived in Zenodo upon acceptance and are available to reviewers as a supplementary archive.

### Box 1. Food choice as a tug-of-war

Imagine the intake an animal chooses as a ring held in place by ropes. Each fitness trait pulls the ring uphill on its own landscape: lifespan towards the diet that would lengthen life, reproduction towards the diet that would increase egg production. How hard each trait pulls is its weight, *ω_k_*, the quantity we want to know. The animal also pays for eating, because food takes time to handle, fills the gut and can be toxic, so costs pull the ring towards eating less. Finally, the foods offered limit where the ring can go, like walls that can push back but cannot pull.

If the animal chooses well, the ring is still: all pulls cancel (eqn 2). This gives three questions with testable answers.

1. **Can the measured traits hold the ring still?** If every trait pulls towards the same side, no weighting can cancel them, and something else must be pulling. The signed gap Γ measures how far the pulls are from surrounding the ring.
2. **If they can, how hard does each pull?** The tensions that cancel the pulls are the weights. With as many independent ropes as one more than the number of nutrients, the tensions are unique; with more ropes, a range of tensions works equally well, and the data give a range.
3. **If they cannot, where is the missing rope?** The missing pull must come from the side that no rope covers. Its direction tells us what an unmeasured objective must do – for example, make the animal eat less carbohydrate.

A ring held still is not necessarily at the top of a hill; it can also sit on a saddle. The second-order condition checks that the chosen intake is a true optimum (a Pareto compromise), not a pass. Many choice treatments sharpen all three answers, because the same weights and costs must hold the ring still in every one of them.

**In biological terms.** *Pull*: the diet change that would most improve a trait. *Cost*: anything that makes eating more less worthwhile – handling time, gut filling, dilution, toxicity. *Wall*: a limit set by the foods offered; with two foods, an animal cannot reach a protein:carbohydrate ratio more extreme than the more extreme food, so if it would prefer to go further it stays pressed against that ratio. *Missing pull*: the direction in which an unmeasured objective (a trait, a nutrient or a cue not in the analysis) must push to explain the choice. *Single- and multi-target mode*: analysing one choice at a time, or all treatments of an experiment together.

