## Supplementary Material for "Revealing fitness priorities from nutritional choices"

### Supporting Information for
### “**Revealing fitness priorities from nutritional choices**”

#### S1. The model in full

**Landscapes.** Each trait $k$ is a surface $W_k(\boldsymbol{x})$ on the link scale of a generalised linear model with a log link (quasi-Poisson errors), so that $W_k = \log E[y_k]$. Our default surface is the full quadratic polynomial in the $d$ nutrients; cubic polynomials and thin-plate regression splines (Wood, 2017) are used as robustness checks (S6). Traits for which lower values are better enter with a negative sign. When all traits share the same design matrix, the surface of any weighted composite $\sum_k \omega_k W_k$ has coefficients $\sum_k \omega_k \boldsymbol{\beta}_k$, so weighted landscapes never need refitting.

**Proportional coordinates.** We express gradients in log-intake coordinates $z_j = \log(x_j/\hat{x}_j)$, in which the gradient of $W_k$ is $\tilde{\boldsymbol{g}}_k = D\nabla W_k(\hat{\boldsymbol{x}})$, $D = \mathrm{diag}(\hat{\boldsymbol{x}})$. Each component is an elasticity: the proportional change in trait $k$ per proportional change in nutrient $j$. Angles between arrows are then independent of the units in which nutrients are measured, and, because an increasing transformation of a trait rescales its gradient by a positive factor, the direction of $\tilde{\boldsymbol{g}}_k$ is invariant to how the trait is transformed. Directions are reported as angles from the protein axis: $0^\circ$ more protein, $90^\circ$ more carbohydrate, $180^\circ$ less protein, $270^\circ$ less carbohydrate.

**The inverse problem.** The chosen intake is modelled as

$$\hat{\boldsymbol{x}} \in \arg\max_{\boldsymbol{x} \in X} \Big[ \sum_k \omega_k W_k(\boldsymbol{x}) - \sum_m \kappa_m C_m(\boldsymbol{x}) \Big], \qquad \omega_k \geq 0, \ \textstyle\sum_k \omega_k = 1, \ \kappa_m \geq 0. \tag{S1}$$

In a two-food choice with food compositions (per unit of food) $\boldsymbol{a}_1, \boldsymbol{a}_2$, the feasible set is the cone $X = \{v_1 \boldsymbol{a}_1 + v_2 \boldsymbol{a}_2 : v_1, v_2 \geq 0\}$; in a no-choice treatment it is the ray $\{v\boldsymbol{a}\}$.

**First-order (balance) condition.** If $\hat{\boldsymbol{x}}$ is optimal, there are $\omega$, $\kappa$ and multipliers $\mu_j \geq 0$ for active inequality constraints (and free multipliers $\nu_l$ for equality constraints, as on a no-choice ray) such that

$$\sum_k \omega_k \tilde{\boldsymbol{g}}_k + \sum_m \kappa_m \tilde{\boldsymbol{c}}_m + \sum_j \mu_j \tilde{\boldsymbol{n}}_j + \sum_l \nu_l \tilde{\boldsymbol{e}}_l = \boldsymbol{0}, \tag{S2}$$

with $\tilde{\boldsymbol{c}}_m = -D\nabla C_m$, $\tilde{\boldsymbol{n}}_j$ the inward normals of active walls and $\tilde{\boldsymbol{e}}_l$ the normals of equality constraints, all multiplied by $D$ (Karush, 1939; Kuhn and Tucker, 1951). Points that satisfy eqn S2 are Pareto-critical (Smale, 1973): there is no direction in which all traits increase at once while costs and walls are respected. Maximising a weighted sum always yields Pareto-optimal points (Geoffrion, 1968); conversely, every Pareto-optimal point can be obtained this way when the trade-off is convex, but not necessarily otherwise (Miettinen, 1999; Ehrgott, 2005).

**Walls.** A wall's multiplier $\mu_j$ is a shadow price: the gain in $F$ the animal would obtain if the wall were relaxed slightly. The wall acts only along its normal, but $\mu_j$ varies with position, food composition and the weights. At a target on a wall, the combined pull of traits and costs splits into a part across the wall, which must point into it ($\mu_j \geq 0$) and is absorbed, and a part along the wall, which must be balanced by costs. Equality constraints (no-choice rays) absorb pulls of either sign across the ray. The analysis is carried out in the subspace orthogonal to equality normals.

**Costs.** A one-currency cost is $\kappa f(V)$ with $V = \boldsymbol{a}^\top \boldsymbol{x}$ and $f$ increasing. Its gradient is $\kappa f'(V)\boldsymbol{a}$, so its arrow $-D\boldsymbol{a}$ depends on the currency but not on the shape of $f$, and the first-order verdict is identical for linear, quadratic, power or saturating costs of the same currency. Currencies used: total nutrients ($\boldsymbol{a} = \mathbf{1}$); food volume ($V = \sum_i v_i$, i.e. $\boldsymbol{a} = A^{-\top}\mathbf{1}$ for the foods offered, $A = [\boldsymbol{a}_1, \boldsymbol{a}_2]$); food dry mass (for *Drosophila*, $1.689P + C$, from the composition of yeast); a proportional scale of intake ($\boldsymbol{a} = 1/\hat{\boldsymbol{x}}$, arrow $-(1, \ldots, 1)$ in log coordinates: eating proportionally less of everything); and nutrient-specific costs ($\boldsymbol{a} = \boldsymbol{e}_j$, one per nutrient). The ‘ray’ currency $\boldsymbol{a} = \hat{\boldsymbol{x}}/\|\hat{\boldsymbol{x}}\|^2$ (arrow $-D\hat{\boldsymbol{x}}$) is also implemented.

**The balance test.** Eqn S2 holds for some non-negative weights if and only if $\mathbf{0}$ lies in the convex cone of the arrows. In two dimensions this is equivalent to the largest angular gap between neighbouring unit arrows being at most $\pi$. We use the signed gap $\Gamma = (\text{largest gap}) - \pi$; for $d > 2$ the signed distance $\delta_s$ from the origin to the convex hull of the unit arrows (positive outside, minus the distance to the boundary inside). The cost-only check asks whether costs and walls alone balance the target (all $\omega_k = 0$); if so, the traits are not needed and no weights are reported.

**Weights and ranges.** The weights compatible with balance form the polytope

$$\Lambda = \Big\{(\omega, \kappa, \mu) \geq 0,\ \nu :\ \text{eqn S2},\ \textstyle\sum_k \omega_k = 1\Big\}. \tag{S3}$$

Its dimension is $N - r - 1$, where $N$ is the number of effective arrows and $r$ their rank. With $N = d + 1$ arrows in general position, $\Lambda$ is a point and the weights are unique; with $N > d + 1$ the exchange rate $\omega_j/\omega_k$ is set-identified (Manski, 2003). We report its range by two linear programmes each (Charnes–Cooper normalisation $\omega_k = 1$, minimising and maximising $\omega_j$). An end is infinite when the choice can be balanced with $\omega_k = 0$; this means the choice cannot rule out that trait $k$ plays no role, not that it is infinitely unimportant. Because a ratio with zero denominator is hard to read, we also report each trait's share $\omega_k/\sum\omega$. When weights are unique we report the bootstrap median and 95% interval; when they are not, no central value is reported, because the data give no distribution within the range, and each end is reported with its own bootstrap median and interval.

**Second-order condition.** A balanced point is a local maximum if the Hessian of the Lagrangian is negative definite on the tangent space $T$ of the active constraints:

$$\boldsymbol{u}^\top \Big(\sum_k \omega_k H_k - \sum_m \kappa_m \nabla^2 C_m\Big)\boldsymbol{u} < 0 \quad \text{for all } \boldsymbol{u} \in T,\ \boldsymbol{u} \neq \mathbf{0}. \tag{S4}$$

Because the gradient of the Lagrangian vanishes at a balanced point, the sign pattern of this Hessian does not depend on the coordinates (Sylvester's law of inertia), and its eigenvalues are the principal curvatures of the weighted landscape (Morimoto et al., 2022). Points that satisfy both conditions are locally Pareto-optimal; we call such a target a Pareto compromise, distinct from the ‘rules of compromise’ that describe where feeding stops on a single imbalanced food (Simpson and Raubenheimer, 1993; Raubenheimer and Simpson, 1997). For a one-currency cost, the cost Hessian is $\tilde{\kappa}(e/V)\boldsymbol{a}\boldsymbol{a}^\top$ with $\tilde{\kappa} = \kappa f'(V)$ identified by the first-order condition and $e = Vf''/f'$ the elasticity of marginal cost ($e = 0$ linear, 1 quadratic, $p - 1$ for $f = V^p$). Writing $H_\omega = \sum \omega_k H_k$ in the basis $(\hat{\boldsymbol{a}}, \boldsymbol{q})$ of $T$ with $\boldsymbol{q} \perp \boldsymbol{a}$, stability requires $\boldsymbol{q}^\top H_\omega \boldsymbol{q} \prec 0$ and

$$e > e_{\min} = \max\left\{0,\ \frac{V}{\tilde{\kappa}\|\boldsymbol{a}\|^2}\left(h_{aa} - h_{aq}h_{qq}^{-1}h_{qa}\right)\right\}. \tag{S5}$$

With several costs, $e_{\min}$ is found by bisection assuming a common $e$. If $\boldsymbol{q}^\top H_\omega \boldsymbol{q}$ is not negative definite, no cost in that currency stabilises the target, which is reported as a pass.

**Missing objective.** If no declared arrow set balances the target, an additional objective with gradient $\tilde{\boldsymbol{h}}$ restores balance if and only if $\tilde{\boldsymbol{h}} \in -\mathrm{cone}\{\tilde{\boldsymbol{g}}_k, \tilde{\boldsymbol{c}}_m, \tilde{\boldsymbol{n}}_j\}$. We report this cone (in two dimensions, an interval of angles) and its central direction, the negative of the minimum-norm point of the convex hull of the unit arrows. The magnitude of a missing objective cannot be estimated; its existence and direction can.

**Multi-target mode.** One parameter vector $\theta = (\omega, \kappa, \lambda, \sigma_b)$ is fitted to all treatments $t$. Each cost is $f_m(V) = \kappa_m V + \lambda_m V^2/2$ (linear: $\lambda = 0$; quadratic: $\kappa = 0$). For each treatment the predicted intake $\boldsymbol{x}_t^*(\theta)$ maximises $F$ over the food amounts $\boldsymbol{v} \geq 0$. With quadratic landscapes and linear or quadratic costs, $F$ is a quadratic function of $\boldsymbol{v}$, and its global maximum on the box $[0, v_{\max}]$ is found exactly by enumerating the faces of the box. The bound $v_{\max}$ is 1.5 times the largest total intake in the no-choice design; no predicted intake of the reported models reached it (0 of 37 treatments in *Drosophila*, 0 of 28 in each *G. bimaculatus* model), so the predictions do not depend on it. Observed treatment means are modelled as $\log \bar{\boldsymbol{x}}_t = \log \boldsymbol{x}_t^*(\theta) + \boldsymbol{b}_t + \boldsymbol{\varepsilon}_t$, with $\boldsymbol{b}_t \sim N(0, \sigma_b^2 I)$ and $\boldsymbol{\varepsilon}_t$ the sampling error of the mean (for no-choice treatments, only the total amount eaten is informative). Weights are parameterised on the logit scale, costs on the log scale. Models are fitted by Nelder–Mead from the best of a grid of starting values and compared by AICc (Burnham and Anderson, 2002). Predictive accuracy is assessed by leave-one-treatment-out cross-validation; the exchange rate by profile likelihood; and uncertainty that includes landscape error by a bootstrap that refits the landscapes on flies resampled within diets and perturbs treatment means by their standard errors.

#### S2. Chance and penalisation

Adding costs makes balance easier, as adding predictors raises $R^2$. Two null models quantify how often balance arises by chance. The *empirical null* $\pi$ is the fraction of the no-choice design region (the convex hull of observed intakes, sampled uniformly) at which the fitted arrows, with the same declared costs evaluated at each point, are balanced. It asks how special the observed choice is compared with any diet the animals could have been eating. The *uniform null* is the probability that $K$ trait arrows with independent uniformly random directions are balanced together with the fixed cost arrows; without costs, Wendel's theorem gives $P = 1 - 2^{-(N-1)} \sum_{k=0}^{d-1} \binom{N-1}{k}$ (Wendel, 1962). We report, for each target and cost set, the probability of balance across bootstrap replicates ($s$), $\pi$ under both nulls, the chance-corrected support $(s - \pi)/(1 - \pi)$, and the share of design diets that are less balanced than the target. When $\pi$ is large (e.g. 0.84 for nutrient-specific costs in *Drosophila*), balance with that cost set is weak evidence on its own.

#### S3. Bootstrap and inference

In each replicate we resample individuals with replacement within no-choice diets (keeping all traits of an individual together), refit every landscape, resample choice individuals within treatments (or, for digitised means, perturb the mean on the log scale with the assumed standard error), and recompute every quantity, including the empirical null. Inference on balance uses the signed gap $\Gamma$, which has no boundary at zero; a non-negative distance from balance would make bootstrap intervals invalid (Andrews, 2000). Binary verdicts (balanced, stable, cost set needed) are reported as proportions of replicates. Exchange rates are summarised on the log scale.

#### S4. Reliability flag

Each unique exchange rate carries a flag computed from two pre-declared quantities: the conditioning $c$, the smallest singular value of the matrix of unit balancing arrows augmented with a row of ones (small $c$ means the weights rest on a near-cancellation), and the spread $R$, the ratio of the 97.5% to the 2.5% bootstrap quantile of the rate. Rates are *robust* if $c \geq 0.15$ and $R \leq 3$, *imprecise* if $c \geq 0.15$ and $3 < R \leq 10$, and *fragile* otherwise; a target at the edge of the design raises the flag one level, and a target outside the design is always fragile. When the weights are not unique in most replicates the rate is reported as a range instead, with the median of each end over bootstrap replicates and a 95% interval for each end. *Calibration.* In the simulation study (S5; Table S10), rates flagged robust in the correct world had 95% intervals covering the true rate in 90% of 147 cases, and imprecise rates in 93% of 40; in the world with a hidden objective, where single-target rates are biased by construction, no rate was flagged robust, and the coverage of the rates flagged imprecise or fragile fell to 43% (imprecise) and 62% (fragile). The flag therefore separated trustworthy from untrustworthy estimates in the direction intended, and the thresholds were kept.

#### S5. Simulation study

We simulated 50 experiments in each of two scenarios using the known-truth world of Fig. S1: (A) choices generated by lifespan and reproduction with weights (0.4, 0.6) and a linear cost of food volume; (B) the same with a hidden third objective, rising with protein, weighted 0.40 (lifespan 0.25, reproduction 0.35). Each experiment comprised 24 no-choice diets and six choice treatments analysed with B = 100 bootstrap replicates. Fig. S4 compares estimated with true signed gaps and shows the coverage of exchange-rate intervals at interior choices. In scenario A, single-target estimates at interior choices had median 1.44 (interquartile range 1.27–1.63; true 1.5), and 95% intervals covered the true rate in 90% of 191 interior targets; estimated and true signed gaps were closely correlated ($r = 0.93$). Choices against a food wall (109 targets) were balanced in all replicates and returned ranges (see below). In scenario B, the single-target test almost never declared a choice unexplained (0% of interior and 1% of walled targets had a lower 95% bound of $\Gamma$ above zero), because the hidden pull was absorbed by reweighting the measured traits or by the walls; the probability of balance at interior choices fell from 0.98 to 0.71. The rates estimated at different interior choices of the same experiment, however, disagreed: the median standard deviation of the log rate across treatments was 0.70 with a hidden objective and 0.03 without (Fig. 2c). Single-target tests are therefore conservative, and consistency of weights across treatments is the more powerful diagnostic of a missing objective.

**Ranges at walled choices.** Ranges are summarised by the median of each end over bootstrap replicates and by a 95% interval for the range, from the 2.5% quantile of the lower end to the 97.5% quantile of the upper end over replicates; ends that are infinite in a replicate are kept as infinite, so an end is open whenever more than 2.5% of replicates allow a zero weight. To check these intervals we simulated 40 further experiments of scenario A (B = 100), storing for every walled choice the point estimate and the bootstrap replicates of both ends; 85 targets were reported as ranges. The median range contained the true rate in about half of cases, so the median range alone is not an interval estimate: at a walled choice the true weights sit near the edge of the compatible set, and the ends themselves are estimated with error. The percentile interval of the range contained the true rate in 80 of 85 cases (94%; 95% binomial interval 87–98%). We compared it with four alternatives built for interval-identified parameters or for biased bound estimates (Table S12): intervals of Imbens and Manski (2004) and Stoye (2009), a bias-reversing (basic) bootstrap of each end, and a percentile interval corrected for the median bias of each end. None improved coverage at equal width: the alternatives reached 94–98% coverage with closed intervals 8–53% wider. We therefore report ranges with the percentile interval (Table S2).

**Multi-target mode: interval coverage and cost selection.** We simulated 20 (W1) and 12 (W2) experiments in two worlds with a linear cost of food volume: W1, weights (0.40, 0.60), and W2, weights (0.25, 0.75), each with 24 no-choice diets and 12 choice treatments, and fitted the multi-target model with three candidate currencies (food volume, total nutrients, protein and carbohydrate). The true currency had the lowest AICc in every experiment (median $\Delta$AICc to the next model 153 and 148), and $z = \ln(\omega_2/\omega_1)$ was recovered with little bias (median error $-0.05$ and 0.03).

**Intervals for weights.** The multi-target fit is a two-step estimator: landscapes are fitted first and treated as known when the choice parameters are fitted. We compared four intervals for $z$ on the same simulated experiments (Table S11), judging each by coverage and by width relative to an ideal width, 3.92 times the standard deviation of $\hat{z}$ across experiments, so that coverage gained by excess width would be detected. (i) The profile likelihood, which treats the landscapes as known, was far too narrow (coverage 13% and 50%). (ii) The landscape bootstrap (landscapes refitted to individuals resampled within diets; choice means perturbed by their standard errors; B = 40) covered the true value in 95% (20 experiments) and 92% (12) of experiments with intervals narrower than ideal (median width 0.55 and 1.09 against 0.67 and 1.43). (iii) A Murphy–Topel correction (Murphy and Topel, 1985) in Wald form, $\hat{z} \pm 1.96\,(V_2 + V_L)^{1/2}$, with $V_2$ from the curvature of the profile deviance and the landscape contribution $V_L$ estimated by refitting the choice parameters on resampled landscapes (choice data fixed; derivative-based estimates of $V_L$ were unstable because the predicted intake moves onto and off food walls), covered 93% and 100% at a width similar to the bootstrap. (iv) Rescaling the profile deviance by the same correction gave open-ended intervals in a third of experiments, because the profile is not quadratic. The landscape bootstrap and the Wald-form correction are therefore both valid when the weights are away from zero, and agree. In both empirical systems, however, one weight lies at or near zero (lifespan in *Drosophila*; development speed in *G. bimaculatus*), where symmetric intervals are invalid (Andrews, 2000); there we base inference on the distribution of landscape-bootstrap refits and report profile bounds only as conditional on the fitted landscapes.

**Profile bounds across landscape refits.** As a further check we carried landscape uncertainty into the profile bounds themselves: the landscapes were refitted to individuals resampled within diets (choice data fixed), the multi-target model was refitted and its 95% profile bounds were located by root-finding in each refit, and the interval reported runs from the 2.5% quantile of the lower bounds to the 97.5% quantile of the upper bounds. This construction adds the choice-data uncertainty of each profile to the spread of the landscapes, and in the simulated worlds it over-covered: it contained the true value in every experiment (20 of 20 and 12 of 12) with intervals wider than ideal (median width 0.77 against an ideal 0.67, and 2.60 against 1.43 with a third open-ended; Table S11). It is therefore conservative, and the landscape bootstrap remains the interval of record. The simulation used 100 refits per experiment because each experiment requires its own set of refits; the over-coverage reflects the construction, which adds the full profile width to the spread of the landscapes, rather than the number of refits. With 1000 refits, the conservative lower bound on $\ln(\omega_{\text{eggs}}/\omega_{\text{lifespan}})$ in *Drosophila* was 1.07 (eggs valued at least 2.9 times lifespan; median over refits 2.29, i.e. 9.9 times), still excluding equal weights. In *G. bimaculatus* the conservative upper bound on $\ln(\omega_{\text{speed}}/\omega_{\text{mass}})$ was 0.28 (median $-0.94$), so this most conservative construction does not exclude equal weights, whereas the landscape bootstrap does (990 of 1000 refits weighted mass above speed; 97.5% quantile $-0.47$). Monte Carlo convergence of these summaries is shown in Fig. S7: all had stabilised after a few hundred refits, and the conservative bounds moved substantially between 20 and 300 refits, which is why 1000 were used.

#### S6. Robustness and sensitivity (*Drosophila*)

**Surface type and trait scale.** The balance verdict at the nine choice targets is shown for quadratic, cubic and thin-plate surfaces and three trait scales in Fig. S2. With traits only, $\Gamma$ was large and positive under every specification.

**No-choice diets.** On every no-choice diet containing protein, both traits would have increased had flies eaten more of the same food (Fig. S3), so the amount eaten in no-choice treatments is also explained only with a cost of eating.

**Multi-target model comparison.** Table S1 lists all cost models fitted in multi-target mode. In the best model, the largest misfits were the high-sucrose choice treatments with concentrated yeast, in which flies ate less protein than predicted, and the most dilute and most concentrated no-choice diets, on which flies ate respectively less and more than predicted.

**What do flies maximise?** Table S5 compares, within the best cost model, free weights with three named hypotheses: lifetime egg production (equal weights on log lifespan and log daily eggs, because $\log(\text{lifetime eggs}) = \log(\text{lifespan}) + \log(\text{daily eggs})$), the daily egg rate only, and lifespan only, each with costs re-estimated and fitted from several starting points; and, as a direct check, lifetime egg production fitted as a single trait. Likelihood-ratio tests have one degree of freedom (the weight is fixed). For every fly, lifetime eggs equal lifespan times daily eggs exactly. The two constructions nevertheless differ, because the landscapes model expected values: $\log E[LD] = \log E[L] + \log E[D] + \log\{1 + \text{cov}(L, D)/(E[L]E[D])\}$. Within diets, lifespan and daily eggs were weakly correlated (median $r = 0.09$, range $-0.20$ to $0.57$), so the directly fitted surface lay 0.01–0.27 log units above the composite one across the 28 diets. Their uphill directions at the nine choice targets differed by at most $3^\circ$. With the full data both constructions were rejected against the daily rate ($\Delta\text{AICc} = 91$ and $58$); with diet means, the composite was rejected ($\Delta\text{AICc} = 17$) but the direct construction only weakly ($\Delta\text{AICc} = 3.3$; analysis/26).

**Intake window and age.** Choice intake was recorded cumulatively every 3 days up to day 24, while flies died (191 flies with data at day 3, 65 at day 24). Table S6 refits the best model with cumulative intake over each window from days 0–3 to 0–24. Table S7 treats each 3-day interval of each treatment as a separate target (72 choice targets plus the 28 no-choice diets) and compares one weight for all ages with one weight per interval (costs shared), using all flies or only flies alive at day 24. Because the landscapes come from whole-life no-choice data, an age effect would be read as a change in priorities with constant fitness consequences. Weights near the boundary (lifespan weight near zero) make this test conservative.

**Within-diet confounding.** Within a diet, flies in better condition may both eat more and live longer or lay more eggs, which would inflate the estimated benefit of eating more. Fitting the landscapes to the 28 diet means only removes this within-diet variation (Tables S3 and S4). With these landscapes, traits alone still never balanced the choice ($\Gamma = 127^\circ$–$153^\circ$), the missing pull still pointed to less carbohydrate, and the same cost model was preferred, though narrowly ($\Delta\text{AICc} = 4.5$). The weight on lifespan was then 0.07 rather than zero (eggs valued about 14 times as much as lifespan), with a poorer fit, and lifetime egg maximisation was rejected when the traits were weighted equally ($\Delta\text{AICc} = 17$) but only weakly when lifetime egg number was fitted directly ($\Delta\text{AICc} = 3.3$; Table S5). The choice-intake window (days 0–3 to 0–24) did not change these conclusions: the lifespan weight stayed at zero, costs changed by about 10% or less, and lifetime maximisation was rejected in every window (Table S6); a separate weight for each 3-day interval did not improve the fit (Table S7).

#### S7. Result profiles

Table S2 gives the full result profile for every target and declared cost set.

#### S8. The full concept figure

Fig. S1 shows all steps of the method in the known-truth world.

#### S9. Data sources

- *Drosophila melanogaster*: no-choice data (28 diets, 36 females each; protein and carbohydrate eaten, lifespan, lifetime and daily egg production) and choice data (nine yeast × sucrose solution pairs) from Lee et al. (2008). Choice intake: individual flies (5 blocks × 9 treatments × 5 replicates; cumulative protein and carbohydrate eaten at 3-day intervals; provided by K. P. Lee). We used mean daily intake over days 0–6, matching the no-choice intakes, which were measured over the first 6 days (Lee et al., 2008); two values flagged by the data owner were excluded. Results for every cumulative window from days 0–3 to 0–24 are in Table S6, and results with treatment means digitised from the published figure were indistinguishable. Yeast was taken to contain 45% protein and 24% carbohydrate by mass.

- *Teleogryllus commodus*: daily protein and carbohydrate intake, lifespan and daily reproductive effort by sex, and choice intake in four diet pairs (Rapkin et al., 2017). Diet identities are not in the data file, so bootstrap strata were defined by the realised protein fraction.

- *Gryllodes sigillatus*: no-choice intake, egg production (females), calling effort (males) and encapsulation ability (implant darkness), and choice intake in four diet pairings (Rapkin et al., 2018).

- *Gryllus bimaculatus*, final (eighth) nymphal stadium. No-choice: 204 individuals on 24 diets (21–84% protein plus carbohydrate by dry mass; protein:carbohydrate from 5:1 to 1:8), with dry food eaten over the stadium, initial and adult dry mass, stadium duration and somatic protein and lipid content (Kwon and Lee, 2025); protein and carbohydrate eaten were computed from food eaten and diet composition. Choice: cumulative dry mass of each of two foods eaten over the stadium (mean ± SE) in four treatments pairing p35:c7 or p28:c5.6 with p7:c35 or p5.6:c28 (% protein:% carbohydrate; 73 nymphs), digitised from Fig. 1 of Kwon and Lee (2024) by measuring bar heights in pixels on the article PDF rendered at 400 dpi; protein and carbohydrate intakes were computed from the food compositions. The implied protein:carbohydrate ratios (0.55, 0.78, 0.48, 0.63) agree with the means of individual ratios reported in the text (0.56, 0.75, 0.50, 0.59), the small differences being those expected between a ratio of means and a mean of ratios. Both experiments used final-instar nymphs from the same laboratory and protocol, with intake measured over the whole stadium; the no-choice cohort is larger than and separate from the no-choice experiment reported by Kwon and Lee (2024), whose intakes on the shared 42% diets are similar. Standard errors of choice intake were propagated by the delta method and, in the bootstrap, by perturbing the treatment means on the log scale.

- Fungal cultivar (*Leucoagaricus gongylophorus*) of the leafcutter ant *Atta colombica*. Landscapes: in vitro cultivar growth area ($mm^2$) and staphyla density (number per $mm^2$) on agar-based substrates of known protein and carbohydrate content (%; 798 cultures in two experiments, entered as a covariate; Shik et al. 2021; Crumière et al. 2021). Targets: 1000 bootstrap replicates of the biomass-weighted protein and total non-structural carbohydrate content (%) of plant fragments collected by free-ranging colonies at two field sites in Panama, urban Gamboa (six colonies, 13 plant species) and rainforest Pipeline Road (six colonies, 30 species) (Shik et al., 2026). Each site is one choice target, analysed in single-target mode; the compositions of the plant material available to colonies are not known, so no food walls were imposed. The choice is made by the colony, so the weights describe how colonies value the traits of their cultivar.

Repositories: *D. melanogaster* no-choice data as archived with Lee et al. (2008) (individual choice data: K. P. Lee, to be archived with this paper [confirm permission]); *T. commodus*, Dryad doi:10.5061/dryad.7jv49; *G. sigillatus*, Dryad doi:10.5061/dryad.qv437; *G. bimaculatus*, Dryad doi:10.5061/dryad.2v6wwq01z; leafcutter-ant cultivar landscapes and foraged compositions, Dryad doi:10.5061/dryad.zw3r228q8 (Shik et al., 2026). All data files, with metadata, are in the data archive accompanying this paper.

#### S10. *Gryllus bimaculatus*: model comparison, hypotheses and body composition

Landscapes of adult dry mass and of development speed (the inverse of stadium duration, entered as stadium duration with sign $-1$) were fitted as log-link quadratic surfaces of protein and carbohydrate eaten over the stadium, with initial dry mass as a covariate (Fig. S6). Table S8 compares cost currencies in multi-target mode, and Table S9 the named hypotheses. Because $\log(\text{mass}/\text{duration}) = \log \text{mass} + \log \text{speed}$, equal weights correspond to maximising mean growth rate over the stadium. Fit diagnostics are in Fig. S5.

**Body composition.** With somatic protein and lipid content as the two traits, the same cost model (food mass, protein and carbohydrate) was again preferred (Table S8). Nymphs weighted somatic protein above lipid ($\omega_{\text{protein}} = 0.75$; profile-likelihood interval for $\ln(\omega_{\text{lipid}}/\omega_{\text{protein}})$ from $-1.75$ to $-0.50$, i.e. protein valued 1.6 to 5.8 times as much as lipid); with the fitted landscapes, equal weights were rejected (likelihood ratio 8.0), as were protein alone (21.9) and lipid alone (26.9) (Table S9); across 1000 landscape refits protein was weighted above lipid in 92%, so equal weights cannot be excluded once landscape uncertainty is included. This is a secondary analysis: the two components are parts of the same adult mass, and their weights describe how the choice trades structural against stored reserves.

#### S11. Software

All analyses were run in R. The analysis engine (landscape fitting with analytic derivatives, the balance test, weight ranges by linear programming, stability, missing-objective cones, null models, bootstrap, result profiles and the multi-target likelihood) is provided in the code archive and will be released as functions of the `nutrigon` package. `run_all.R` reproduces every analysis, figure and table. Because a full rerun takes about 10 hours, the archive also includes a 30-second consistency check (`analysis/25_consistency_checks.R`). It refits the landscapes and the best multi-target models of both systems from the raw data and from scratch, regenerates the first ten landscape-bootstrap replicates of each system from their stored random seeds, compares the compiled likelihood with a pure-R version, recomputes the single-target signed gaps, and checks the data files and the key numbers quoted here against the saved results; all 28 checks pass.

### Supporting figures and tables

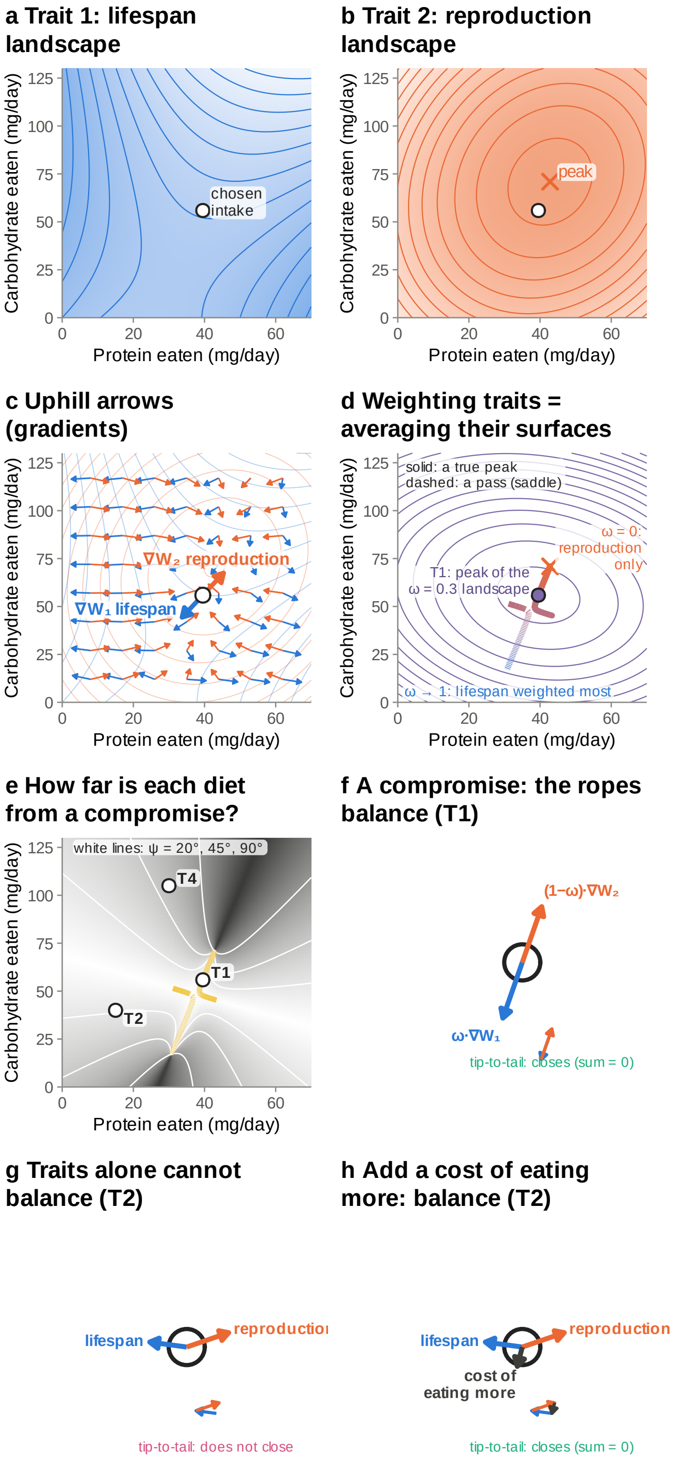


**Figure S1: All steps of the method, in a world with known landscapes** (continued overleaf). (a, b) Fitted landscapes $W_1(P, C)$ (lifespan; a saddle with no interior peak) and $W_2(P, C)$ (reproduction; an interior peak, $\times$). (c) Each trait's uphill arrow at every intake; the model uses only the arrows where the animal eats (bold). (d) $F = \omega W_1 + (1 - \omega)W_2$: coefficients average exactly, and as $\omega$ runs from 0 to 1 the optimum of $F$ traces the compromise curve (solid, true peaks; dashed, passes; contours, $\omega = 0.3$). (e) $\psi$, the angle between $\nabla W_1$ and $-\nabla W_2$ (traits only): $\psi = 0$ only on the compromise (Pareto-critical) curve, in yellow; darker, farther from it. (f) At T1 the weighted pulls cancel ($\omega = 0.3$). (g) At T2 both traits pull partly towards eating more, so no weighting cancels them. (h) A declared cost of eating more closes the polygon ($\omega = 0.46$, $\kappa > 0$): the KKT condition $\sum_k \omega_k \nabla W_k + \kappa c = 0$.

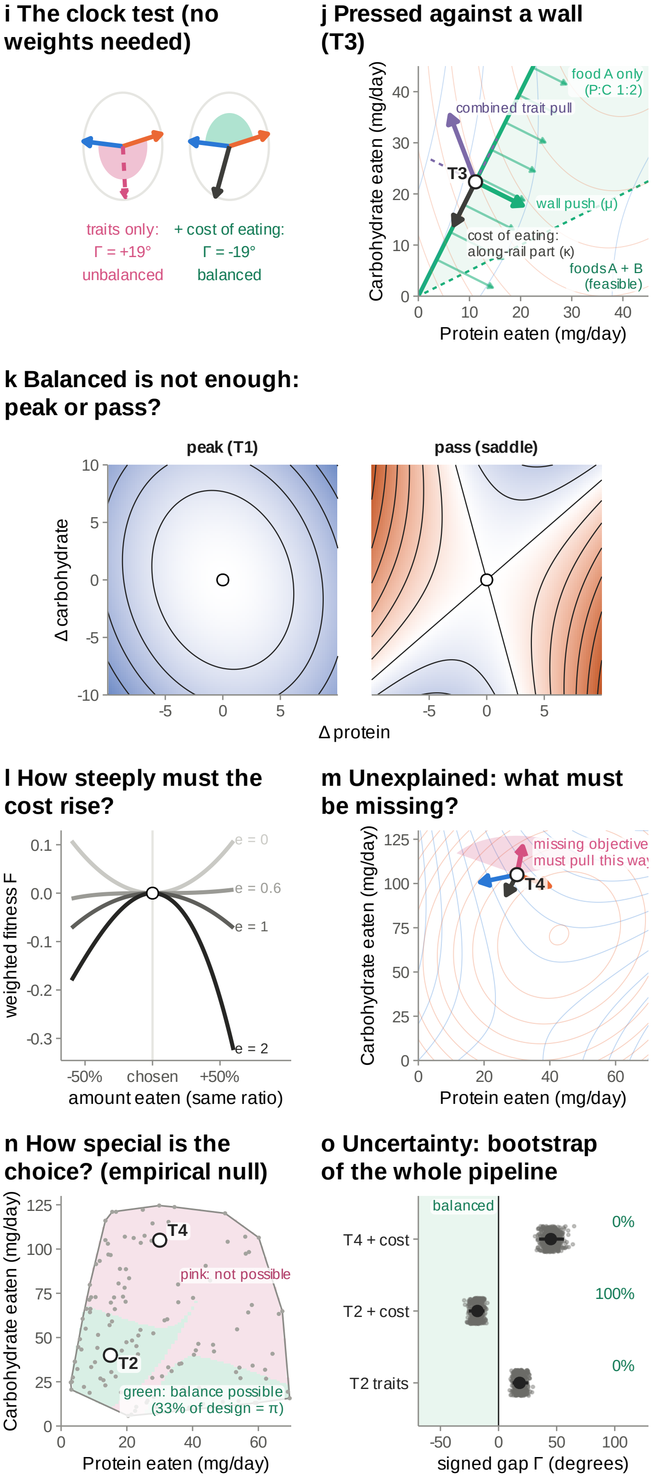


**Figure S1: (continued)** (i) The clock test: only arrow directions matter; when all declared arrows fit within half the circle nothing balances them, and the empty gap shows where help must come from. (j) A choice pressed against a food wall: the wall resists only the part of the pull that crosses it, perpendicular to the wall but with a strength that varies along it (faint green arrows); the along-rail part must meet a cost. (k) The weighted landscape around a balanced point: a peak (left, a Pareto compromise) or a saddle (right). (l) A slice along ‘eat more’: the choice is a peak only if the cost of eating rises steeply enough ($e > e_{\min}$). (m) At T4 lifespan, reproduction and the cost pull into one half; an unmeasured objective must pull from the pink cone (here, towards more carbohydrate). (n) The empirical null: across the diets of the experiment (grey), how often traits and cost would balance by chance (green). (o) Bootstrap of the whole pipeline (500 refits; landscapes and choice resampled together): inference uses $\Gamma$, which can be negative; numbers give the percentage of refits balanced.

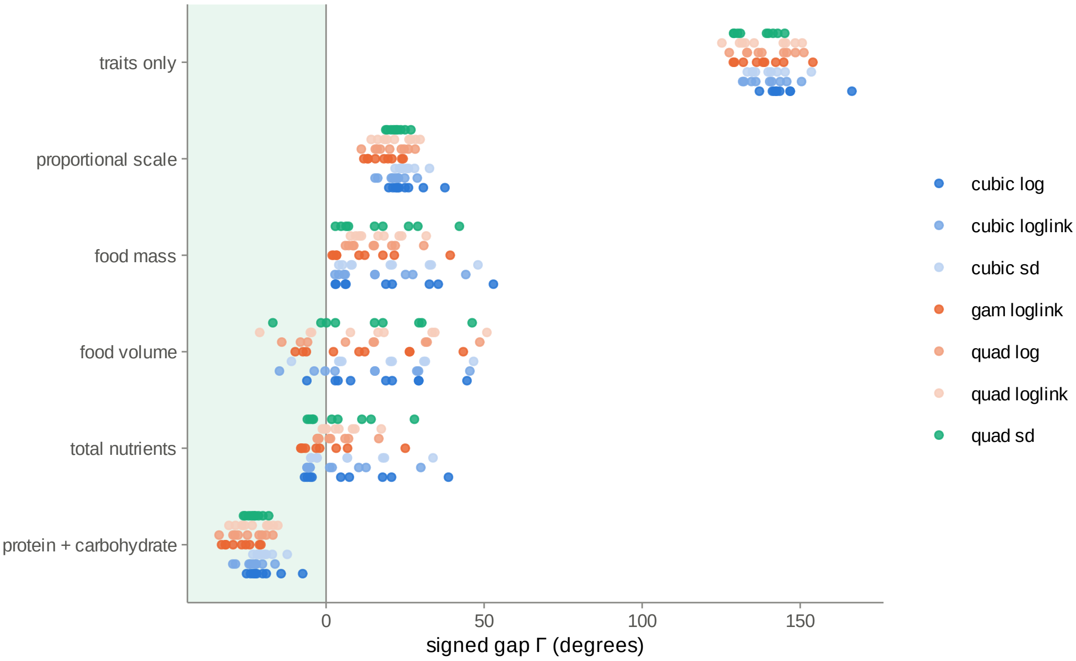



**Figure S2: Robustness of the balance test to surface type and trait scale** (*Drosophila*, nine choice targets).

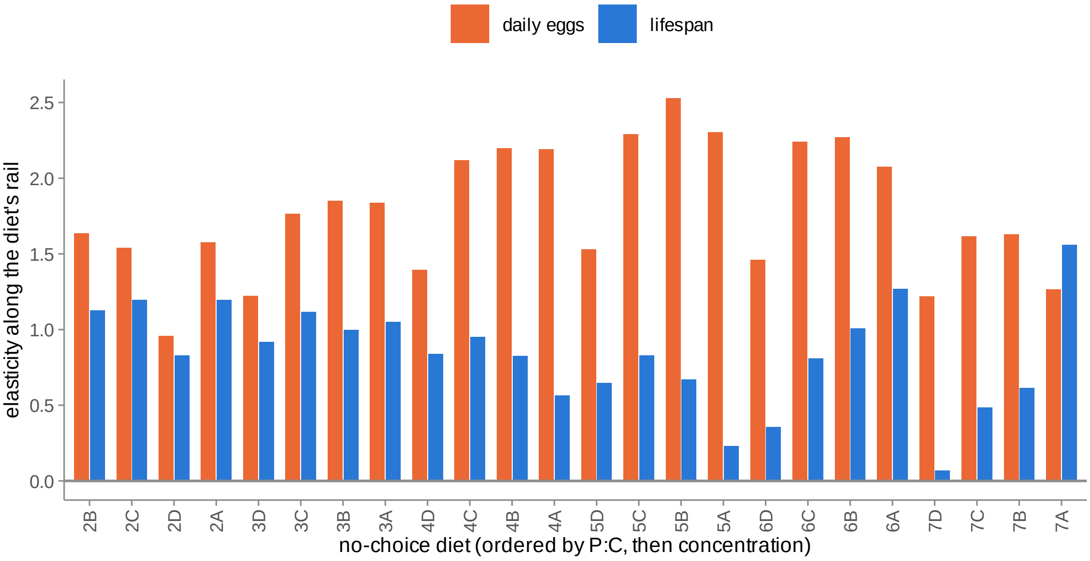



**Figure S3: No-choice diets as one-dimensional tests.** Elasticity of each trait along the rail of each no-choice diet at the amount eaten. Positive values mean the trait would increase if flies ate more of the same food.

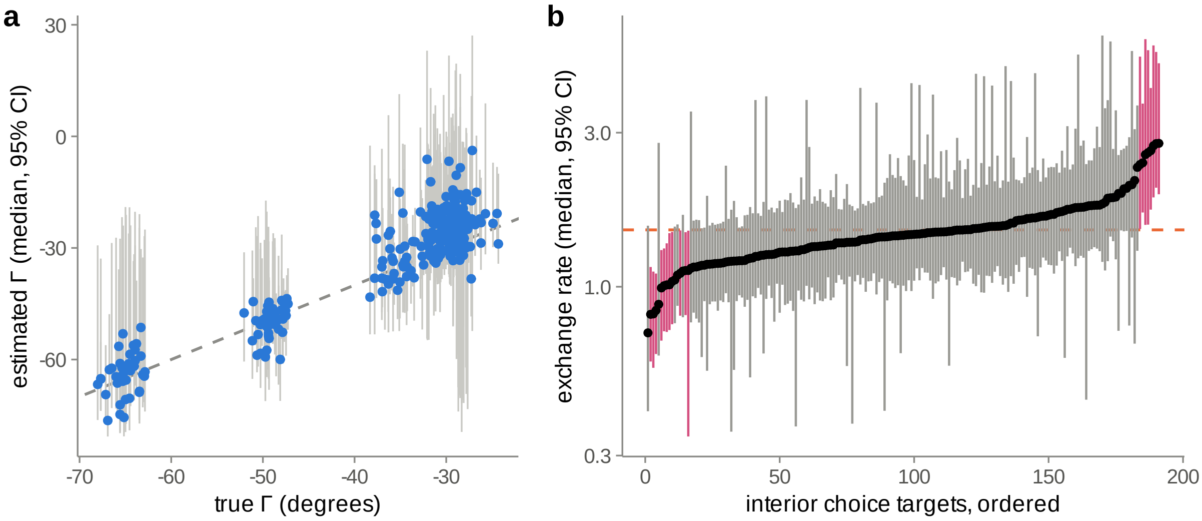


**Figure S4: Simulation study, scenario A.** (a) Estimated versus true signed gap $\Gamma$ (food-volume cost). (b) 95% intervals of the exchange rate at interior choices; pink, intervals that miss the true rate.

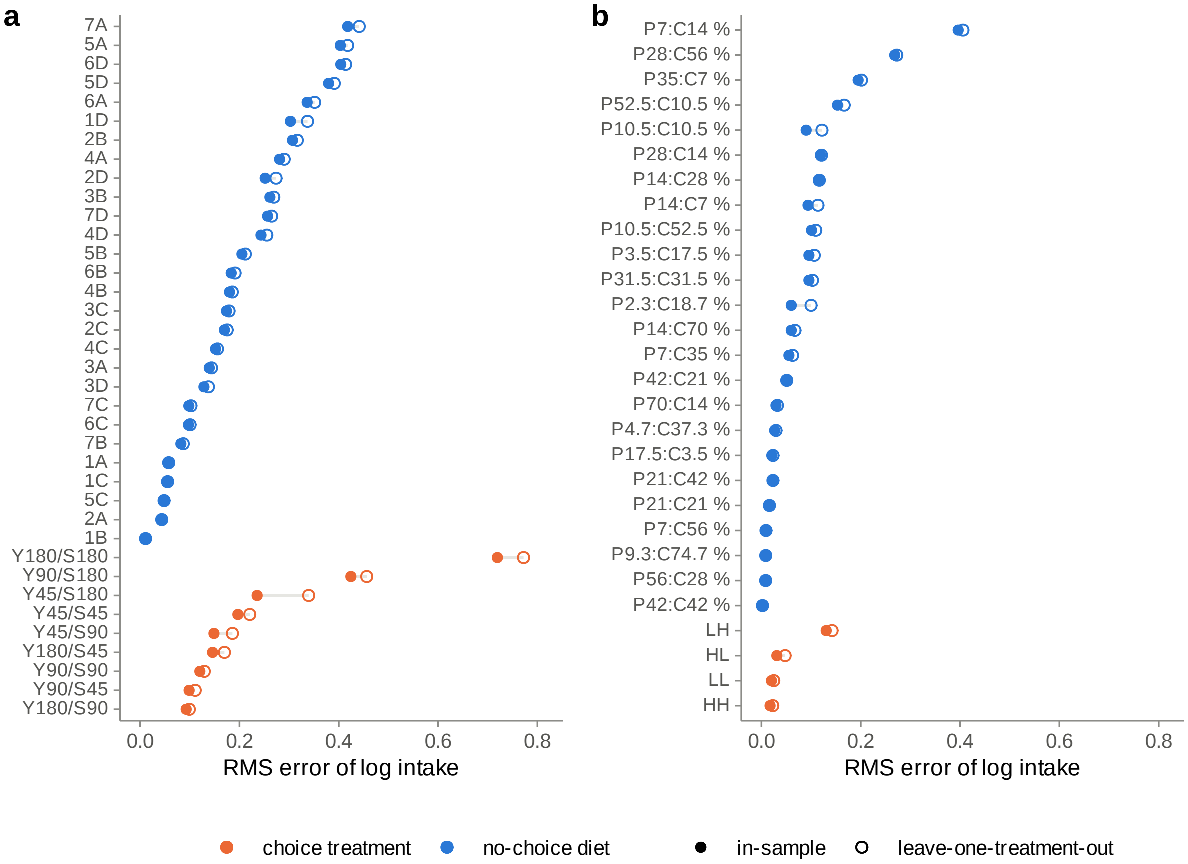


**Figure S5: Fit diagnostics of the two multi-target models**, (a) *Drosophila* (9 choice treatments, 28 no-choice diets) and (b) *G. bimaculatus* (4 choice treatments, 24 no-choice diets). Root-mean-square error of log intake for each treatment: in-sample residual (filled) and prediction for the treatment when it is left out of the fit (open). Choice treatments: both coordinates; no-choice diets: total intake. *G. bimaculatus* diets are labelled by % protein and % carbohydrate.

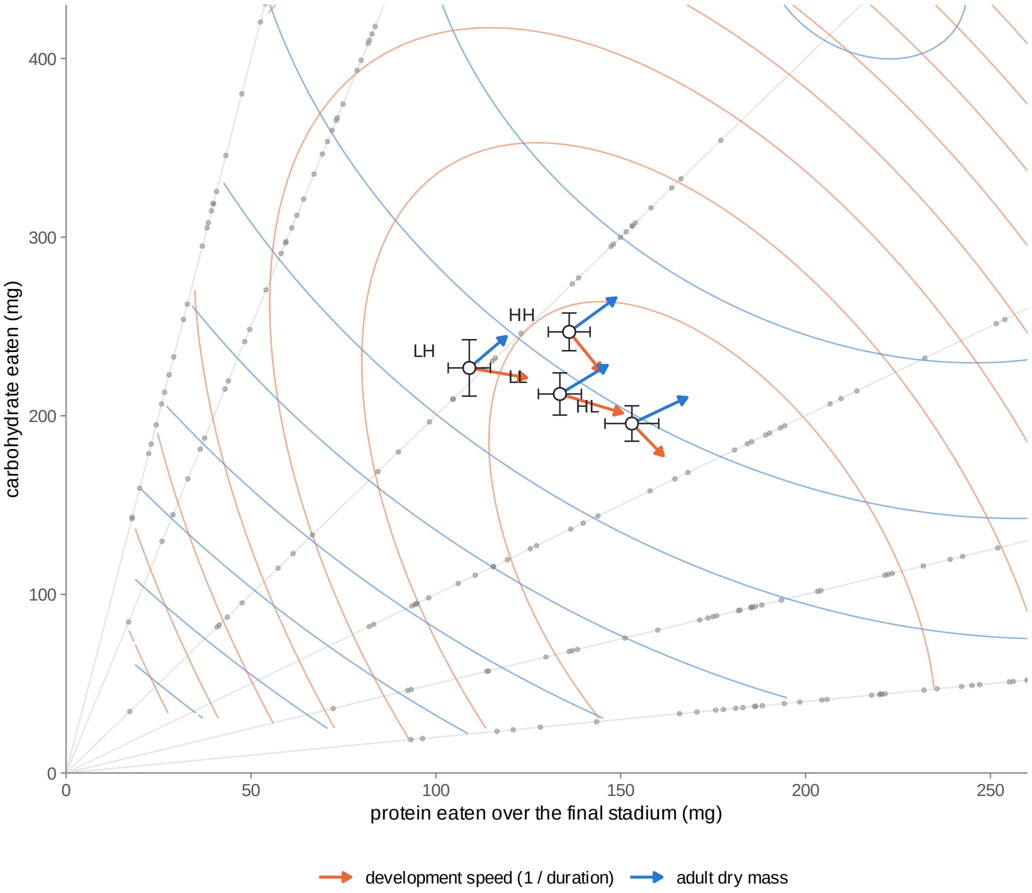


**Figure S6: *Gryllus bimaculatus* landscapes and choice targets.** Fitted landscapes of adult dry mass (blue) and development speed (orange) over protein and carbohydrate eaten during the final stadium; grey, the 204 no-choice nymphs on 24 diets (lines: diet ratios); open circles, choice targets (mean ± SE, digitised from Kwon and Lee 2024); arrows, uphill directions of both traits at each target in log-intake coordinates.

**Table S1: Multi-target model comparison** (*Drosophila*). $k$, number of parameters; $n$, number of log-intake observations; $\sigma_b$, treatment-level scatter on the log scale.

| Data | Costs | Shape | k | n | AICc | omega lifespan | sigma b | dAICc |
|---|---|---|---|---|---|---|---|---|
| choice + no-choice | food volume + protein + carbohydrate | linear | 5 | 46 | 17.8 | 0.000 | 0.244 | 0.0 |
| choice + no-choice | food volume + protein + carbohydrate | quadratic | 5 | 46 | 25.3 | 0.000 | 0.269 | 7.5 |
| choice + no-choice | food volume + total nutrients | linear | 4 | 46 | 41.6 | 0.000 | 0.338 | 23.8 |
| choice + no-choice | food volume + total nutrients | quadratic | 4 | 46 | 47.4 | 0.000 | 0.361 | 29.6 |
| choice + no-choice | protein + carbohydrate | linear | 4 | 46 | 50.7 | 0.308 | 0.374 | 32.9 |
| choice + no-choice | protein + carbohydrate | quadratic | 4 | 46 | 50.8 | 0.370 | 0.375 | 33.0 |
| choice + no-choice | total nutrients | quadratic | 3 | 46 | 52.4 | 0.000 | 0.392 | 34.6 |
| choice + no-choice | total nutrients | linear | 3 | 46 | 54.2 | 0.000 | 0.400 | 36.4 |
| choice + no-choice | food mass | linear | 3 | 46 | 92.3 | 0.000 | 0.610 | 74.5 |
| choice + no-choice | food mass | quadratic | 3 | 46 | 93.3 | 0.000 | 0.617 | 75.5 |
| choice + no-choice | food volume | quadratic | 3 | 46 | 121.0 | 0.000 | 0.837 | 103.2 |
| choice + no-choice | food volume | linear | 3 | 46 | 123.9 | 0.000 | 0.863 | 106.1 |
| choice only | food volume + protein + carbohydrate | linear | 5 | 18 | 10.2 | 0.206 | 0.182 | 0.0 |
| choice only | food volume + protein + carbohydrate | quadratic | 5 | 18 | 16.2 | 0.000 | 0.229 | 6.0 |
| choice only | protein + carbohydrate | linear | 4 | 18 | 18.4 | 0.201 | 0.283 | 8.2 |
| choice only | protein + carbohydrate | quadratic | 4 | 18 | 18.4 | 0.020 | 0.283 | 8.2 |
| choice only | total nutrients | quadratic | 3 | 18 | 19.5 | 0.000 | 0.324 | 9.3 |
| choice only | total nutrients | linear | 3 | 18 | 19.5 | 0.000 | 0.324 | 9.3 |
| choice only | food volume + total nutrients | linear | 4 | 18 | 19.8 | 0.000 | 0.296 | 9.6 |
| choice only | food volume + total nutrients | quadratic | 4 | 18 | 20.4 | 0.000 | 0.302 | 10.2 |
| choice only | food mass | quadratic | 3 | 18 | 44.1 | 0.000 | 0.662 | 33.9 |
| choice only | food mass | linear | 3 | 18 | 44.1 | 0.000 | 0.662 | 33.9 |
| choice only | food volume | linear | 3 | 18 | 55.5 | 0.403 | 0.911 | 45.3 |
| choice only | food volume | quadratic | 3 | 18 | 56.1 | 0.409 | 0.927 | 45.9 |

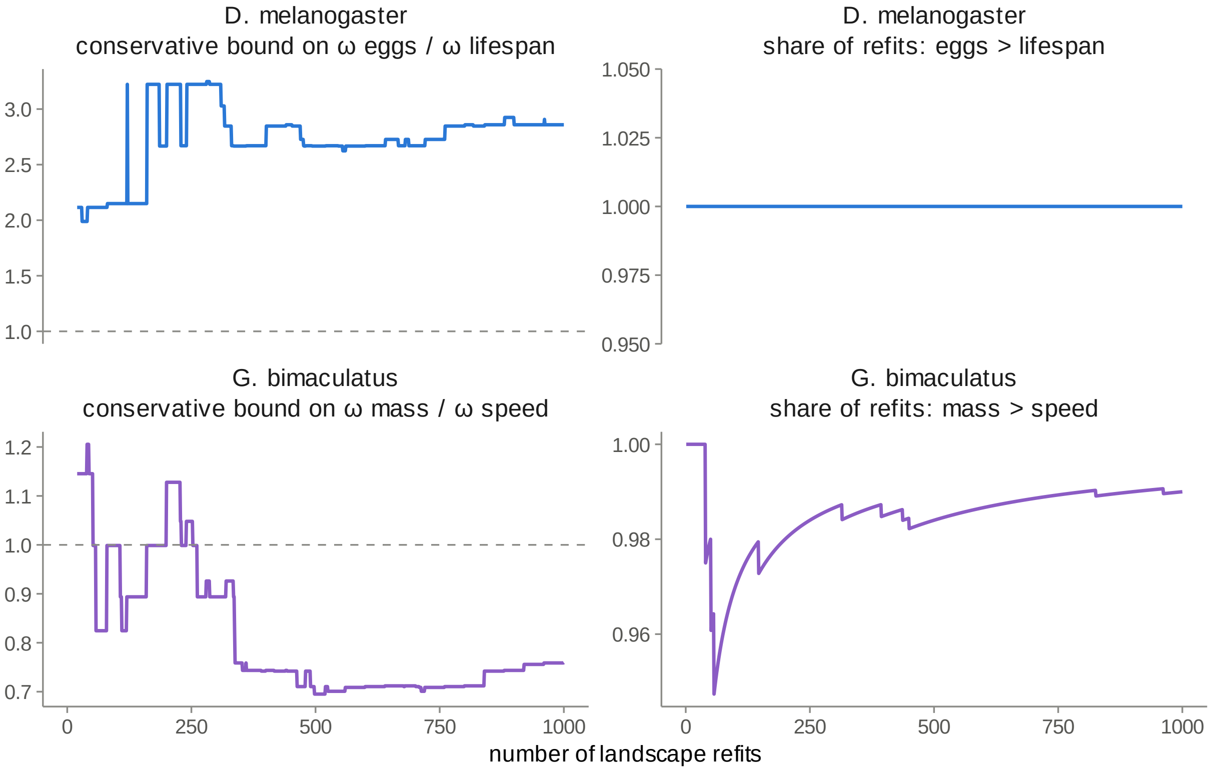


**Figure S7: Monte Carlo convergence of landscape-refit summaries.** Running value of each summary as landscape refits accumulate (1000 refits): the share of refits weighting eggs above lifespan (*Drosophila*) or mass above speed (*G. bimaculatus*), and the conservative profile bound on the exchange rate across refits (dashed, exchange rate 1, i.e. equal weights).

**Table S2: Result profiles for every target and declared cost set.** $\Gamma$, signed gap (degrees; median [95% interval]); P(bal.), proportion of bootstrap replicates balanced; $\pi$ emp., empirical null; exchange rate, trait 2 / trait 1 on the log scale, as an estimate [95% interval] (reliability flag) or as the range compatible with the choice (median ends) with its 95% interval in brackets and the share of the total weight on trait 1; P(Pareto comp.), proportion of balanced replicates that are a Pareto compromise with a linear cost; missing pull, direction (degrees) when unbalanced.

| Target | Cost set | Gamma | P(bal.) | pi emp. | Exchange rate | P(Pareto comp.) | Missing pull |
| --- | --- | --- | --- | --- | --- | --- | --- |
| Y180/S180 | intake | -1 [-6, 2] | 0.69 | 0.35 | 13 [4.1, 232] (fragile) | 1.00 | |
| Y180/S45 | intake | 17 [7, 28] | 0.00 | 0.35 | not balanced (P = 0.00) | | 323 |
| Y180/S90 | intake | 8 [1, 16] | 0.01 | 0.35 | not balanced (P = 0.01) | | 329 |
| Y45/S180 | intake | -1 [-5, 3] | 0.59 | 0.35 | 16 [4.3, 252] (fragile) | 1.00 | |
| Y45/S45 | intake | 4 [-2, 10] | 0.12 | 0.35 | not balanced (P = 0.12) | | 332 |
| Y45/S90 | intake | 0 [-5, 4] | 0.49 | 0.35 | not balanced (P = 0.49) | | 342 |
| Y90/S180 | intake | -0 [-5, 4] | 0.54 | 0.35 | 18 [4.6, 251] (fragile) | 1.00 | |
| Y90/S45 | intake | 9 [1, 17] | 0.01 | 0.35 | not balanced (P = 0.01) | | 325 |
| Y90/S90 | intake | 3 [-3, 8] | 0.17 | 0.35 | not balanced (P = 0.17) | | 335 |
| Y180/S180 | mass | 8 [3, 12] | 0.00 | 0.18 | not balanced (P = 0.00) | | 341 |
| Y180/S45 | mass | 32 [22, 42] | 0.00 | 0.18 | not balanced (P = 0.00) | | 316 |
| Y180/S90 | mass | 23 [16, 31] | 0.00 | 0.18 | not balanced (P = 0.00) | | 322 |
| Y45/S180 | mass | 9 [4, 13] | 0.00 | 0.18 | not balanced (P = 0.00) | | 339 |
| Y45/S45 | mass | 18 [12, 24] | 0.00 | 0.18 | not balanced (P = 0.00) | | 325 |
| Y45/S90 | mass | 11 [6, 15] | 0.00 | 0.18 | not balanced (P = 0.00) | | 336 |
| Y90/S180 | mass | 11 [5, 15] | 0.00 | 0.18 | not balanced (P = 0.00) | | 336 |
| Y90/S45 | mass | 24 [16, 32] | 0.00 | 0.18 | not balanced (P = 0.00) | | 317 |
| Y90/S90 | mass | 16 [10, 22] | 0.00 | 0.18 | not balanced (P = 0.00) | | 328 |
| Y180/S180 | nutrients | -15 [-21, -11] | 1.00 | 0.84 | range 0.84–∞ [0.64–∞] (share of weight on trait 1: 0–54%) | 0.99 | |
| Y180/S45 | nutrients | -29 [-38, -19] | 1.00 | 0.84 | range 0.53–∞ [0.32–∞] (share of weight on trait 1: 0–65%) | 0.93 | |
| Y180/S90 | nutrients | -27 [-33, -21] | 1.00 | 0.84 | range 0.7–∞ [0.54–∞] (share of weight on trait 1: 0–59%) | 0.97 | |
| Y45/S180 | nutrients | -17 [-22, -13] | 1.00 | 0.84 | range 0.81–∞ [0.62–∞] (share of weight on trait 1: 0–55%) | 0.98 | |
| Y45/S45 | nutrients | -26 [-33, -20] | 1.00 | 0.84 | range 0.73–∞ [0.55–∞] (share of weight on trait 1: 0–58%) | 0.98 | |
| Y45/S90 | nutrients | -19 [-24, -14] | 1.00 | 0.84 | range 0.8–∞ [0.61–∞] (share of weight on trait 1: 0–56%) | 0.98 | |
| Y90/S180 | nutrients | -18 [-24, -14] | 1.00 | 0.84 | range 0.81–∞ [0.62–∞] (share of weight on trait 1: 0–55%) | 0.98 | |
| Y90/S45 | nutrients | -31 [-39, -24] | 1.00 | 0.84 | range 0.65–∞ [0.48–∞] (share of weight on trait 1: 0–61%) | 0.97 | |
| Y90/S90 | nutrients | -23 [-29, -18] | 1.00 | 0.84 | range 0.78–∞ [0.61–∞] (share of weight on trait 1: 0–56%) | 0.98 | |
| Y180/S180 | scale | 30 [24, 34] | 0.00 | 0.14 | not balanced (P = 0.00) | | 330 |
| Y180/S45 | scale | 16 [7, 26] | 0.00 | 0.14 | not balanced (P = 0.00) | | 323 |
| Y180/S90 | scale | 18 [12, 24] | 0.00 | 0.14 | not balanced (P = 0.00) | | 324 |
| Y45/S180 | scale | 28 [23, 32] | 0.00 | 0.14 | not balanced (P = 0.00) | | 329 |
| Y45/S45 | scale | 19 [12, 25] | 0.00 | 0.14 | not balanced (P = 0.00) | | 325 |
| Y45/S90 | scale | 26 [21, 31] | 0.00 | 0.14 | not balanced (P = 0.00) | | 328 |
| Y90/S180 | scale | 27 [21, 31] | 0.00 | 0.14 | not balanced (P = 0.00) | | 328 |
| Y90/S45 | scale | 14 [6, 21] | 0.00 | 0.14 | not balanced (P = 0.00) | | 322 |
| Y90/S90 | scale | 22 [16, 27] | 0.00 | 0.14 | not balanced (P = 0.00) | | 326 |
| Y180/S180 | traits | 151 [144, 157] | 0.00 | 0.00 | not balanced (P = 0.00) | | 269 |
| Y180/S45 | traits | 132 [120, 144] | 0.00 | 0.00 | not balanced (P = 0.00) | | 265 |
| Y180/S90 | traits | 131 [124, 138] | 0.00 | 0.00 | not balanced (P = 0.00) | | 268 |
| Y45/S180 | traits | 148 [142, 153] | 0.00 | 0.00 | not balanced (P = 0.00) | | 269 |
| Y45/S45 | traits | 133 [125, 140] | 0.00 | 0.00 | not balanced (P = 0.00) | | 268 |
| Y45/S90 | traits | 145 [138, 150] | 0.00 | 0.00 | not balanced (P = 0.00) | | 269 |
| Y90/S180 | traits | 145 [139, 151] | 0.00 | 0.00 | not balanced (P = 0.00) | | 269 |

**Table S2:** (continued)

| Target | Cost set | Gamma | P(bal.) | pi emp. | Exchange rate | P(Pareto comp.) | Missing pull |
|---|---|---|---|---|---|---|---|
| Y90/S45 | traits | 125 [116, 133] | 0.00 | 0.00 | not balanced (P = 0.00) | | 266 |
| Y90/S90 | traits | 135 [128, 142] | 0.00 | 0.00 | not balanced (P = 0.00) | | 269 |
| Y180/S180 | volume | 8 [3, 12] | 0.00 | 0.18 | not balanced (P = 0.00) | | 341 |
| Y180/S45 | volume | -21 [-26, -14] | 1.00 | 0.76 | 0.59 [0.37, 0.96] (robust) | 0.05 | |
| Y180/S90 | volume | -5 [-11, 2] | 0.91 | 0.60 | 6.7 [2.9, 72] (fragile) | 1.00 | |
| Y45/S180 | volume | 51 [46, 55] | 0.00 | 0.06 | not balanced (P = 0.00) | | 318 |
| Y45/S45 | volume | 18 [12, 24] | 0.00 | 0.18 | not balanced (P = 0.00) | | 325 |
| Y45/S90 | volume | 34 [29, 39] | 0.00 | 0.08 | not balanced (P = 0.00) | | 324 |
| Y90/S180 | volume | 34 [27, 39] | 0.00 | 0.08 | not balanced (P = 0.00) | | 325 |
| Y90/S45 | volume | -5 [-13, 3] | 0.91 | 0.60 | 6.3 [2.8, 69] (fragile) | 1.00 | |
| Y90/S90 | volume | 16 [10, 22] | 0.00 | 0.18 | not balanced (P = 0.00) | | 328 |
| T. commodus F | intake | 29 [8, 123] | 0.00 | 0.28 | not balanced (P = 0.00) | | 133 |
| T. commodus F | nutrients | -36 [-45, 62] | 0.81 | 0.70 | range 1.3–∞ [0.54–∞] (share of weight on trait 1: 0–43%) | 1.00 | |
| T. commodus F | scale | 9 [-8, 107] | 0.18 | 0.29 | not balanced (P = 0.18) | | 121 |
| T. commodus F | traits | 30 [8, 125] | 0.00 | 0.00 | not balanced (P = 0.00) | | 134 |
| T. commodus M | intake | 161 [146, 172] | 0.00 | 0.03 | not balanced (P = 0.00) | | 82 |
| T. commodus M | nutrients | 88 [74, 90] | 0.00 | 0.50 | not balanced (P = 0.00) | | 47 |
| T. commodus M | scale | 133 [119, 145] | 0.00 | 0.08 | not balanced (P = 0.00) | | 68 |
| T. commodus M | traits | 174 [156, 179] | 0.00 | 0.00 | not balanced (P = 0.00) | | 87 |
| G. sigillatus F | intake | 16 [7, 25] | 0.01 | 0.15 | not balanced (P = 0.01) | | 143 |
| G. sigillatus F | nutrients | -45 [-52, -36] | 1.00 | 0.80 | range 0–∞ [0–∞] (share of weight on trait 1: 0–100%) | 0.99 | |
| G. sigillatus F | scale | -0 [-7, 9] | 0.49 | 0.28 | not balanced (P = 0.49) | | 133 |
| G. sigillatus F | traits | 160 [121, 178] | 0.00 | 0.00 | not balanced (P = 0.00) | | 214 |
| G. sigillatus M | intake | -13 [-27, 26] | 0.60 | 0.44 | 7.4 [0.57, 124] (fragile) | 0.40 | |
| G. sigillatus M | nutrients | -41 [-77, -5] | 0.99 | 0.71 | range 0–∞ [0–∞] (share of weight on trait 1: 0–100%) | 0.30 | |
| G. sigillatus M | scale | 4 [-33, 40] | 0.46 | 0.39 | not balanced (P = 0.46) | | 326 |
| G. sigillatus M | traits | 153 [58, 178] | 0.00 | 0.00 | not balanced (P = 0.00) | | 243 |
| G. bimaculatus size_time | intake | 9 [7, 12] | 0.00 | 0.06 | not balanced (P = 0.00) | | 144 |
| G. bimaculatus size_time | nutrients | -50 [-52, -47] | 1.00 | 0.81 | range 0–9.3 [0–141] (share of weight on trait 1: 10–100%) | 1.00 | |
| G. bimaculatus size_time | scale | -5 [-7, -2] | 1.00 | 0.38 | 0.56 [0.23, 1.4] (imprecise) | 1.00 | |
| G. bimaculatus size_time | traits | 95 [60, 129] | 0.00 | 0.00 | not balanced (P = 0.00) | | 188 |
| G. bimaculatus composition | intake | -11 [-14, -7] | 1.00 | 0.59 | 0.89 [0.63, 1.2] (robust) | 1.00 | |
| G. bimaculatus composition | nutrients | -62 [-66, -59] | 1.00 | 0.82 | range 0–∞ [0–∞] (share of weight on trait 1: 0–100%) | 1.00 | |
| G. bimaculatus composition | scale | -17 [-21, -14] | 1.00 | 0.66 | 0.22 [0.17, 0.27] (robust) | 1.00 | |
| G. bimaculatus composition | traits | 138 [133, 144] | 0.00 | 0.00 | not balanced (P = 0.00) | | 229 |
| Cultivar, rainforest | nutrients | -57 [-62, -53] | 1.00 | 0.36 | range 0–∞ [0–∞] (share of weight on trait 1: 0–100%) | 1.00 | |
| Cultivar, urban | nutrients | -54 [-64, -30] | 0.99 | 0.36 | range 0–∞ [0–∞] (share of weight on trait 1: 0–100%) | 1.00 | |
| Cultivar, rainforest | scale | -12 [-17, -8] | 1.00 | 0.25 | 3.2 [1.8, 5.4] (imprecise) | 1.00 | |
| Cultivar, urban | scale | -9 [-19, 3] | 0.96 | 0.25 | 2.4 [0.6, 7.2] (fragile) | 1.00 | |
| Cultivar, rainforest | traits | 141 [126, 150] | 0.00 | 0.00 | not balanced (P = 0.00) | | 232 |
| Cultivar, urban | traits | 133 [31, 149] | 0.00 | 0.00 | not balanced (P = 0.00) | | 240 |

**Table S3: Within-diet confounding: single-target signed gap with landscapes fitted to diet means.**

| Cost set | Gamma range over 9 targets (diet-level landscapes) |
| --- | --- |
| intake | -1 to 8 |
| nutrients | -39 to -15 |
| traits | 127 to 153 |
| volume | -13 to 50 |

**Table S4: Within-diet confounding: multi-target fits with landscapes fitted to diet means.**

| Costs | AICc | omega lifespan | sigma b |
| --- | ---: | ---: | ---: |
| food volume + protein + carbohydrate | 82.6 | 0.067 | 0.518 |
| protein + carbohydrate | 87.1 | 0.000 | 0.560 |
| food volume + total nutrients | 111.4 | 0.000 | 0.734 |

**Table S5: What do flies maximise?** Named hypotheses within the volume + protein + carbohydrate cost model, with landscapes fitted to individual flies (full) or to diet means. LR, likelihood ratio against the best fit with the landscapes held at their fitted values (landscape uncertainty not included; see S5); $\Delta$AICc within each set of landscapes.

| Landscapes | Hypothesis | k | neg. log-lik. | LR | p | dAICc |
| --- | --- | ---: | ---: | ---: | ---: | ---: |
| full | free weights (best fit) | 5 | 3.2 | 0.0 | | 2.5 |
| full | lifetime eggs: equal weights | 4 | 48.7 | 91.2 | $<$0.0001 | 91.2 |
| full | daily egg rate only | 4 | 3.2 | 0.0 | 1.000 | 0.0 |
| full | lifespan only | 4 | 82.3 | 158.3 | $<$0.0001 | 158.3 |
| full | lifetime eggs fitted as one trait | 4 | 32.1 | | | 58.0 |
| diet means | free weights (best fit) | 5 | 35.5 | 0.0 | | 2.3 |
| diet means | lifetime eggs: equal weights | 4 | 44.3 | 17.6 | $<$0.0001 | 17.4 |
| diet means | daily egg rate only | 4 | 35.6 | 0.2 | 0.672 | 0.0 |
| diet means | lifespan only | 4 | 71.5 | 72.0 | $<$0.0001 | 71.8 |
| diet means | lifetime eggs fitted as one trait | 4 | 37.3 | | | 3.3 |

**Table S6: Choice intake window** (*Drosophila*; best cost model refitted for each window). LR lifetime eggs: likelihood ratio against equal weights on log lifespan and log daily eggs.

| Window (days) | Flies | omega lifespan | sigma b | kappa volume | kappa protein | kappa carb. | LR lifetime eggs |
| --- | ---: | ---: | ---: | ---: | ---: | ---: | ---: |
| 0-3 | 191 | 0.00 | 0.22 | 0.172 | 0.0075 | 0.0121 | 96.8 |
| 0-6 | 188 | 0.00 | 0.24 | 0.165 | 0.0080 | 0.0122 | 91.2 |
| 0-9 | 171 | 0.00 | 0.24 | 0.166 | 0.0080 | 0.0119 | 93.0 |
| 0-12 | 149 | 0.00 | 0.24 | 0.171 | 0.0078 | 0.0118 | 93.4 |
| 0-15 | 140 | 0.00 | 0.23 | 0.176 | 0.0077 | 0.0117 | 98.2 |
| 0-18 | 121 | 0.00 | 0.24 | 0.178 | 0.0076 | 0.0116 | 87.9 |
| 0-21 | 97 | 0.00 | 0.24 | 0.182 | 0.0074 | 0.0116 | 89.2 |
| 0-24 | 65 | 0.00 | 0.26 | 0.179 | 0.0074 | 0.0115 | 81.8 |

**Table S7: Do priorities change with age?** One weight for all 3-day intervals versus one weight per interval (costs shared).

| Flies | LR | df | P | AICc one weight | AICc weight per interval |
| --- | ---: | ---: | ---: | ---: | ---: |
| all flies | 0.0 | 7 | 1.00 | 91.5 | 107.1 |
| flies alive at day 24 | 1.7 | 7 | 0.98 | 130.5 | 144.6 |

**Table S8: Multi-target model comparison** (*G. bimaculatus*). Trait 1 is adult mass or somatic protein. $\sigma_b$, treatment-level scatter on the log scale.

| Traits | Costs | k | n | AICc | dAICc | omega trait 1 | sigma b |
|---|---|---|---|---|---|---|---|
| adult mass, development speed | food mass + protein + carbohydrate | 5 | 32 | -49.5 | 0.0 | 0.977 | 0.046 |
| adult mass, development speed | food mass + total nutrients | 4 | 32 | -18.5 | 31.0 | 1.000 | 0.134 |
| adult mass, development speed | food mass | 3 | 32 | -17.4 | 32.1 | 0.754 | 0.142 |
| adult mass, development speed | protein + carbohydrate | 4 | 32 | 17.4 | 66.9 | 0.930 | 0.248 |
| adult mass, development speed | total nutrients | 3 | 32 | 19.5 | 69.0 | 1.000 | 0.271 |
| somatic protein, lipid | food mass + protein + carbohydrate | 5 | 32 | -52.7 | 0.0 | 0.753 | 0.044 |
| somatic protein, lipid | food mass + total nutrients | 4 | 32 | -48.6 | 4.1 | 0.531 | 0.063 |
| somatic protein, lipid | food mass | 3 | 32 | -30.3 | 22.3 | 0.546 | 0.108 |
| somatic protein, lipid | total nutrients | 3 | 32 | 14.2 | 66.9 | 0.521 | 0.247 |
| somatic protein, lipid | protein + carbohydrate | 4 | 32 | 16.7 | 69.4 | 0.650 | 0.246 |

**Table S9: What do crickets maximise?** Named hypotheses as fixed weights within the best cost model; likelihood ratio (LR) against the best fit with the landscapes held at their fitted values, 1 degree of freedom (landscape uncertainty not included; see S5).

| Traits | Hypothesis | LR | P |
|---|---|---|---|
| adult mass, development speed | free weights | 0.00 | |
| adult mass, development speed | adult mass only | 0.01 | 0.91 |
| adult mass, development speed | growth rate (equal weights) | 18.71 | 1.5e-05 |
| adult mass, development speed | development speed only | 76.82 | 1.9e-18 |
| somatic protein, lipid | free weights | 0.00 | |
| somatic protein, lipid | somatic protein only | 21.89 | 2.9e-06 |
| somatic protein, lipid | equal weights (product of protein and lipid) | 7.97 | 0.0047 |
| somatic protein, lipid | lipid only | 26.89 | 2.2e-07 |

**Table S10: Calibration of the reliability flag** (simulation study, single-target exchange rates with a food-volume cost). Coverage, proportion of 95% bootstrap intervals that contain the true rate.

| Scenario | Flag | Estimates | Coverage | Median abs. error (log) |
|---|---|---|---|---|
| A: correct model | fragile | 6 | 0.83 | 0.16 |
| A: correct model | imprecise | 40 | 0.93 | 0.18 |
| A: correct model | robust | 147 | 0.90 | 0.12 |
| B: hidden objective | fragile | 21 | 0.62 | 0.63 |
| B: hidden objective | imprecise | 51 | 0.43 | 0.44 |

**Table S11: Multi-target mode in simulated worlds.** $z = \ln(\omega_2/\omega_1)$; coverage of 95% intervals from the profile likelihood (conditional on the fitted landscapes) and from the landscape bootstrap; proportion of experiments in which the true cost currency (food volume) had the lowest AICc.

| World | Method | Experiments | Coverage | Median width | Open-ended | Ideal width |
|---|---|---|---|---|---|---|
| W1: (0.40, 0.60) | profile likelihood (landscapes fixed) | 15 | 0.13 | 0.03 | 0.00 | 0.67 |
| W1: (0.40, 0.60) | Murphy-Topel, rescaled profile | 15 | 0.80 | 1.04 | 0.33 | 0.67 |
| W1: (0.40, 0.60) | Murphy-Topel, Wald | 15 | 0.93 | 0.56 | 0.00 | 0.67 |
| W1: (0.40, 0.60) | landscape bootstrap (percentile, B = 40) | 20 | 0.95 | 0.55 | 0.00 | 0.67 |
| W1: (0.40, 0.60) | profile bounds across landscape refits (B = 100) | 20 | 1.00 | 0.77 | 0.00 | 0.67 |
| W2: (0.25, 0.75) | profile likelihood (landscapes fixed) | 12 | 0.50 | 0.38 | 0.00 | 1.43 |
| W2: (0.25, 0.75) | Murphy-Topel, rescaled profile | 12 | 1.00 | 1.31 | 0.33 | 1.43 |
| W2: (0.25, 0.75) | Murphy-Topel, Wald | 12 | 1.00 | 1.17 | 0.00 | 1.43 |
| W2: (0.25, 0.75) | landscape bootstrap (percentile, B = 40) | 12 | 0.92 | 1.09 | 0.00 | 1.43 |
| W2: (0.25, 0.75) | profile bounds across landscape refits (B = 100) | 12 | 1.00 | 2.60 | 0.33 | 1.43 |

**Table S12: Intervals for ranges at walled choices** (40 simulated experiments of scenario A, B = 100; 85 targets reported as ranges). Coverage of the true rate; median width (log scale) of the intervals that are closed at both ends; share of intervals open at one end (a weight of zero cannot be excluded).

| Method | Ranges | Coverage | Median width (closed, common set) | Open at one end |
|---|---|---|---|---|
| percentile (reported) | 85 | 0.94 | 2.48 | 0.67 |
| Stoye (2009) | 85 | 0.95 | 2.73 | 0.61 |
| Imbens and Manski (2004) | 85 | 0.94 | 2.73 | 0.61 |
| median-bias-corrected percentile | 85 | 0.98 | 2.68 | 0.67 |
| basic (bias-reversing) bootstrap | 85 | 0.96 | 3.80 | 0.61 |

Rapkin, J., Jensen, K., Archer, C. R., House, C. M., Sakaluk, S. K., del Castillo, E., and Hunt, J. (2018). The geometry of nutrient space-based life-history trade-offs: sex-specific effects of macronutrient intake on the trade-off between encapsulation ability and reproductive effort in decorated crickets. *The American Naturalist*, 191(4):452–474.

Raubenheimer, D. and Simpson, S. J. (1997). Integrative models of nutrient balancing: application to insects and vertebrates. *Nutrition Research Reviews*, 10(1):151–179.

Shik, J. Z., Ditlevsen, M., Posma, A. J., O'Brien, A., Ottesen, K. S., Schougaard, O.-S. B., Larsen, R. S., Rødsgaard-Jørgensen, A., Michelsen, A., Rinnan, R., and Morimoto, J. (2026). Nutritional niches reveal mutualism resilience in urban fungus-farming ants. *Proceedings of the National Academy of Sciences of the USA*.

Shik, J. Z., Kooij, P. W., Donoso, D. A., Santos, J. C., Gomez, E. B., Franco, M., Crumière, A. J. J., Arnan, X., Howe, J., Wcislo, W. T., and Boomsma, J. J. (2021). Nutritional niches reveal fundamental domestication trade-offs in fungus-farming ants. *Nature Ecology & Evolution*, 5:122–134.

Simpson, S. J. and Raubenheimer, D. (1993). A multi-level analysis of feeding behaviour: the geometry of nutritional decisions. *Philosophical Transactions of the Royal Society of London B*, 342(1302):381–402.

Smale, S. (1973). Global analysis and economics I: Pareto optimum and a generalization of Morse theory. In Peixoto, M. M., editor, *Dynamical Systems*, pages 531–544. Academic Press, New York.

Stoye, J. (2009). More on confidence intervals for partially identified parameters. *Econometrica*, 77(4):1299–1315.

Wendel, J. G. (1962). A problem in geometric probability. *Mathematica Scandinavica*, 11:109–111.

Wood, S. N. (2017). *Generalized Additive Models: An Introduction with R*. Chapman and Hall/CRC, Boca Raton, 2 edition.
